# Finding the sweet spot: Controlled gradient chamber reveals physiological mechanisms of fungal nutrient chemotropism

**DOI:** 10.64898/2026.12.25.776796

**Authors:** Nan Xue, Ruby E. Schnirman, Samuel T. Coradetti, Eric R. Dufresne, Lori B. Huberman

## Abstract

Microbes must acquire resources to replicate, form colonies, or infect hosts. Most filamentous fungi have long multinucleate cells that are not motile and exhibit chemotropism to seek out nutrients. Chemotropism is necessary for fungi to thrive in complex environments and is a critical feature of host infection for many plant and animal pathogens. A detailed mechanistic understanding of chemotropism may therefore inform the development of novel treatments for fungal disease. Some details are known about molecular mechanisms of nutrient chemotropism in filamentous fungi, where mitogen-activated protein kinase cascades and other signaling mechanisms play a role. However, little is known about the physiological mechanisms underlying the process. We developed chambers and image processing code to track fungal growth microscopically in a nutrient gradient and tracked the growth of nearly 50,000 hyphae across ten different gradients to analyze glucose chemotropism. We observed chemotropism towards the nonmetabolizable glucose analog 2-deoxyglucose, demonstrating that detection of specific molecules plays a role in chemotropism, as opposed to a model in which chemotropism is simply reflective of increased growth where nutrients are available. Analysis of fungal growth direction, speed, and branching in glucose gradients shows chemotropism is most accurate in a narrow range of glucose concentrations and is accomplished through a combination of fungal cells turning towards nutrients and growing faster when growing towards higher nutrient concentrations. Additionally, we have evidence cells may initiate growth and branch towards nutrients. Longer cells are better able to find and grow up a glucose gradient than shorter cells. These data may suggest fungi may integrate information about relative nutrient concentrations across time and/or the length of the fungal cell to detect nutrients and direct growth towards nutrients. Alternatively, fungal chemotropism could be accomplished through a combination of molecular sensing of nutrients and emergent properties of hyphal network development. Our data suggest a new physiological model through which microbes seek and find nutrients in heterogeneous environments.

## INTRODUCTION

Fungi play vital roles in our ecosystem by acting as key components in environmental nutrient cycling and improving nutrient uptake by plants. Fungi also kill 3.8 million individuals each year [1] and cause devastating crop infestations that threaten global food supplies [2, 3]. To accomplish these beneficial and destructive ecosystem functions, fungi must acquire nutrients in environments with heterogeneous nutrient availability. The vast majority of fungi are filamentous with cells (hyphae) that can grow centimeters to meters in length and contain millions of free-flowing nuclei [4]. Most fungal cells are not motile [5]. Thus, to survive in a heterogeneous environment, fungi exhibit chemotropism to three main classes of stimuli: molecules produced by potential hosts, molecules produced by fungal mating or fusion partners, and nutrients [6]. Fungi use receptors to sense these molecules and grow up the concentration gradient of host hormones, fungal pheromones, or nutrients [5, 7].

Substantial work has focused on mechanisms through which fungi sense and grow towards other fungi for fusion or mating [5]. There have been far fewer studies focused on fungal chemotropism towards hosts and nutrients, both of which are critical for fungal pathogenesis and symbiosis. Prior studies have shown fungi grow in the direction of highest nutrient concentration [6]. The simplest explanation for nutrient chemotropism is that fungi simply grow more in regions where more nutrients are available. However, there is circumstantial evidence nutrient chemotropism is not solely due to increased growth where nutrients exist because not all fungi exhibit preferential growth towards all nutrients [7], suggesting sensing and signaling mechanisms are likely involved. Indeed, in the plant pathogenic fungus *Fusarium oxysporum*, nutrient chemotropism involves signaling through the Fmk1 mitogen-activated protein (MAP) kinase and the downstream transcription factor Ste12 [7]. A subsequent study in the plant pathogen *Verticillium dahliae* identified a role for the Rag GTPase Gtr1 and the GTPase-activating protein Tsc2 in nutrient chemotropism [8].

Despite evidence elucidating some of the molecular details of sensing and signaling critical for nutrient chemotropism, we lack a comprehensive model of how molecular sensing, cellular biology, and colony architecture interact to mediate chemotropism. A recent study tracked fungal nutrient chemotropism in a microfluidic chamber with nonmixing parallel flows of different nutrient compositions [9]. However, in that experimental set-up only hyphae at the flow barrier can detect differences in nutrient concentrations.

Here, we developed a microscopy chamber in which we can establish chemical gradients and image analysis code to quantitatively track hyphal growth across tens of thousands of microscope images. Using this gradient chamber, we exposed the model filamentous fungus *Neurospora crassa* to a range of glucose gradient concentrations and demonstrated that fungal nutrient chemotropism is tuned to respond most strongly to a narrow range of nutrient concentrations. By exposing cells to sugar analogs that cannot be metabolized, we demonstrated that fungal nutrient chemotropism is accomplished, at least in part, by sensing regions of higher nutrient concentration rather than simply growing faster in regions with more nutrients. Our data show fungal glucose chemotropism is primarily accomplished in four ways: (1) hyphae, particularly longer hyphae that have experienced the gradient for an extended time, turn towards higher glucose concentrations, (2) hyphae grow faster when growing towards higher nutrient concentrations, (3) hyphae may branch in the direction of higher nutrient concentrations, and (4) fungi may initiate growth in the direction of higher nutrient concentrations. Longer hyphae that have experienced nutrient gradients for an extended time exhibit stronger nutrient chemotropism than shorter hyphae. These data may suggest that fungal chemotropism is accomplished through the combination of molecular sensing of nutrients with emergent properties of hyphal network development. Alternatively, hyphae may integrate information regarding nutrient availability over time and/or the length of the fungal cell to acquire nutrients in heterogeneous nutrient environments, such as those found in the soil and in plant, animal, and human hosts.

## RESULTS

### Developing a chamber and code to measure fungal nutrient chemotropism

To measure nutrient chemotropism, we first developed a chamber in which we could expose fungal cells to a stable nutrient gradient and observe hyphal growth over an extended period. We generated this nutrient gradient chamber using the diffusion of solutes through a thin liquid film from reservoirs of set solute concentrations (Fig 1A). We placed 0.6 cm^3^ hydrogel blocks 2 mm apart on top of a thin (∼10 µm) liquid film on coverslip glass. Thus, any solutes present in the hydrogel blocks were free to diffuse into the liquid film and from one block to another through the liquid film. Because the volume of the liquid film between the blocks was only ∼0.5 µL while the volume of each hydrogel block was 0.6 mL, the solute concentrations in the hydrogel blocks can be approximated as stable over the course of an experiment lasting multiple hours (Fig 1A). We then placed an oxygen permeable polydimethylsiloxane (PDMS) coverslip over the liquid film to facilitate imaging and avoid evaporation while reducing the effects of directional growth due to oxygen availability.

**Fig 1.**
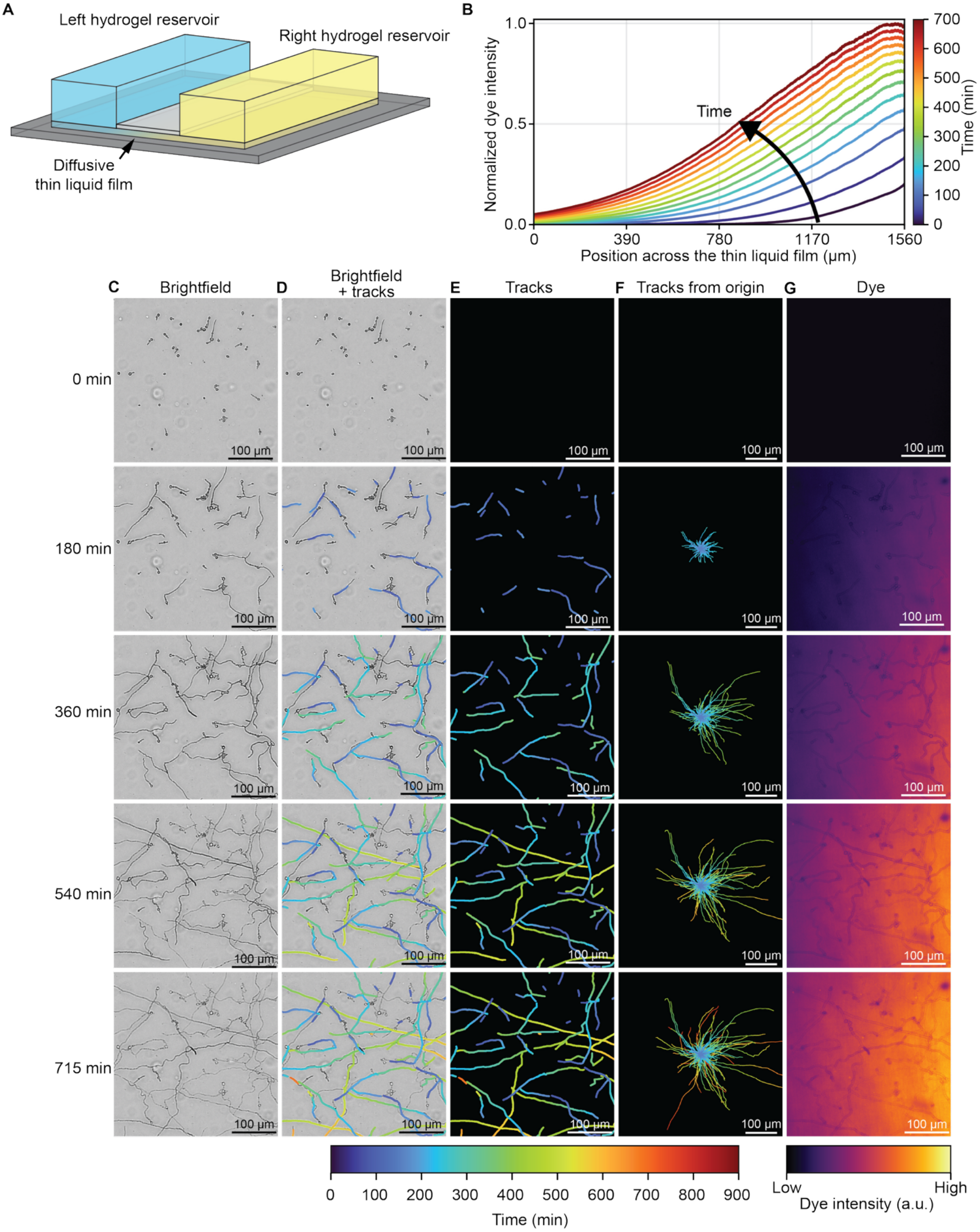
Tracking hyphal growth in a nutrient gradient. **(A)** We placed hydrogel blocks containing different concentrations of solutes on coverslip glass, connected by a thin liquid film that was covered by a PDMS oxygen permeable coverslip. *N. crassa* conidia were inoculated in the thin liquid film and imaged. Any solutes in the hydrogel blocks will diffuse into the liquid film. Because the volume of the hydrogel blocks is so much larger than that of the liquid film, the solute concentration in the blocks can be approximated as stable over the experiment. **(B)** To confirm the formation of a gradient in the chamber, we used Rhodamine B dye. We placed 104 µM Rhodamine B in one block and 0 µM Rhodamine B in the other block and measured dye intensity across the chamber over time. A gradient is already present when imaging begins 1 h after the chamber was set up and increases in intensity over time. Each line shows the dye intensity averaged along the image height and over 27 fields of view from three 0 mM to 1.7 mM glucose chambers (104 µM Rhodamine B in the right (1.7 mM glucose) block). Data is binned in 1 h (12 frame) increments, except for the 0 min data point, which is just taken from the first frame. Intensities are normalized to the lowest and highest value of all lines. The color of the line indicates the time the dye intensity was measured. **(C-G)** We set up a chamber with 0 mM glucose in the left hydrogel block and 1.7 mM glucose in the right hydrogel block. The right hydrogel block also contained 104 µM Rhodamine B to track diffusion of solutes into the thin liquid film. **(C)** We tracked hyphal growth over time microscopically using brightfield imaging. **(D)** We then developed image processing code to track hyphal growth. **(E)** These tracks can be isolated from the brightfield image to assess location, growth direction, and growth speed and **(F)** then placed so all tracks start from a common origin. The color of the tracks indicates the time during the time course that the hyphal growth occurred. **(G)** Dye intensity over time as solutes diffuse into the thin liquid film. The color of the dye indicates the dye intensity. Scale bars are 100 µm. The data underlying graphs in this figure can be found in Dataset S1.

To monitor the nutrient gradients generated in each of our chambers, we simultaneously applied a gradient of Rhodamine B dye. We placed 104 µM Rhodamine B in the right hydrogel reservoir and 0 µM Rhodamine B in the left hydrogel reservoir (Fig 1A) and observed the fluorescence intensity across the liquid film for 12 h. Within 2 h after assembling the chamber, we detected a slight gradient of Rhodamine B across the liquid film and by 4 h after chamber assembly an approximately linear gradient was present across the right half of the chamber (Fig 1B and Movie S1). Over the next 8 h, the slope of the gradient in the region remained approximately linear, and the starting and ending concentrations both steadily increased in intensity such that the dye concentration in the chamber approximately doubled over this period (Fig 1B and Movie S1).

To measure nutrient chemotropism, we used the model filamentous fungus *N. crassa*. We germinated six-day old *N. crassa* conidia in liquid Vogel’s minimal medium with 50 mM ammonium chloride as the nitrogen source (VMM NH_4_Cl) and 1% glucose as the carbon source for 3 h, washed the germlings in VMM NH_4_Cl without a carbon source three times, and inoculated these 3 h germlings into the liquid film of the gradient chamber. To measure hyphal growth, we imaged nine 1.56 mm x 1.56 mm fields of view in the center of the chamber between the hydrogel reservoirs every five min starting 1 h after chamber assembly to allow the gradient to form (Fig 1C).

We developed code that tracks each hyphal tip from where it first appears as a germ tube from a conidium, a germling inoculated into the chamber, a branch of an existing hypha, or a hypha entering the field of view, until it stops growing or leaves the field of view (see Materials and Methods) (Fig S1 and Movie S2). New growth was detected by subtracting images taken 50 min apart (Fig S1A-S1D). To exclude visible changes that were not hyphal growth, we discarded objects that appeared in the later image whose size or shape were not consistent with that of *N. crassa* cells or whose position along the edge of the field of view and/or far from existing hyphae indicated the apparent new growth was likely debris or imaging artifacts like optical shadows or halos. We also discarded new objects that lay mostly on hyphae already present 50 min earlier without extending beyond them, which was typically due to cytoplasmic flow (Fig S1E-S1H). The remaining growth was assigned to individual tips from frame to frame using each tip’s position, growth speed, and growth direction as a guide to associate new growth with previously existing hyphae (Fig S1I).

Because our initial inoculation into the chamber was relatively dense, a major challenge was tracking tip growth that crossed another hypha. To do this, we predicted the location of the tip based on its growth speed and direction and assigned new growth within 30 pixels of an actively growing tip along that track to that actively growing tip even if it crossed another hypha in the process. We classified new growth that began from a hypha and was not in the predicted track of another growing tip as a branch. New growth that touched the image border was assumed to be growing in from the outside. New growth not near another hypha was assumed to be a newly germinating conidium (Fig S1J-S1K).

Using these criteria, we tracked the growing hyphae in the chamber (Fig 1D and S1L and Movie S2). To interrogate the accuracy of our tracking algorithm, we manually analyzed the tracks of approximately a quarter of the hyphae across all experiments. Our tracking algorithm was highly accurate, particularly for long hyphae. Only 681 tracks of the 11,507 tracks (5.9%) that we manually observed contained tracking artifacts (Fig S2). We classified tracking artifacts into four groups. A particular challenge was correctly tracking hyphae after they crossed. We observed two artifacts during crosses: a false tip exchange (1.1% of tracks), when the tips of hyphae were exchanged after the cross causing a false turn in both hyphae (Fig S2A) and a false branch (1.8% of tracks) when one hyphal tip was tracked correctly, but the other hyphal tip was assigned as a branch (Fig S2B). We also detected artifactual branch calls and newly germinated hyphal calls when hyphae turned (2.4% of tracks) or were moving within the liquid film (0.7% of tracks) (Fig S2C-S2D). Because we defined a branch as a new hypha originating more than 25 µm from a spore and a newly germinated hypha as a new hypha originating within 25 µm from a spore, we also occasionally misclassified a branch as a newly germinated hypha and vice versa.

Once the hyphae were tracked, we used the tracks to determine the speed, direction, location, and time within the experiment the growth occurred (Fig 1E and S1L). Finally, to better visualize growth directionality, we aligned the starting position of each hyphal track to a common origin, which made it possible to see qualitative chemotropism towards the right (higher glucose concentration) (Fig 1F and Movie S3). Using our code output, we will quantitatively analyze this chemotropism in the subsequent sections. As described above, to ensure a gradient developed, we always placed 104 µM Rhodamine B in the right hydrogel block and tracked the diffusion of the dye over time (Fig 1G and Movie S1). In total, we tracked 49,188 hyphae in ten different conditions (Fig S3).

### Growth in the chamber in the absence of a gradient has a slight bias towards the hydrogel blocks

To establish the patterns of fungal growth within the chamber, we first grew cells in a chamber with 1.7 mM glucose in both hydrogel reservoirs to establish an approximately uniform concentration of glucose at 1.7 mM across the entire chamber (Fig 2A and Movie S4). Both hydrogels also had VMM NH_4_Cl, and the liquid film was made of VMM NH_4_Cl without a carbon source, so glucose was the only solute diffusing from the hydrogels into the liquid film. As a control for growth that occurred in the absence of added glucose, either from carbon released from the hydrogel blocks, which were made from agarose, or from the extremely limited growth possible on the citrate-phosphate buffer in VMM NH_4_Cl [10], we also inoculated *N. crassa* into chambers with hydrogel blocks containing VMM NH_4_Cl without a carbon source (Fig 2B).

**Fig 2.**
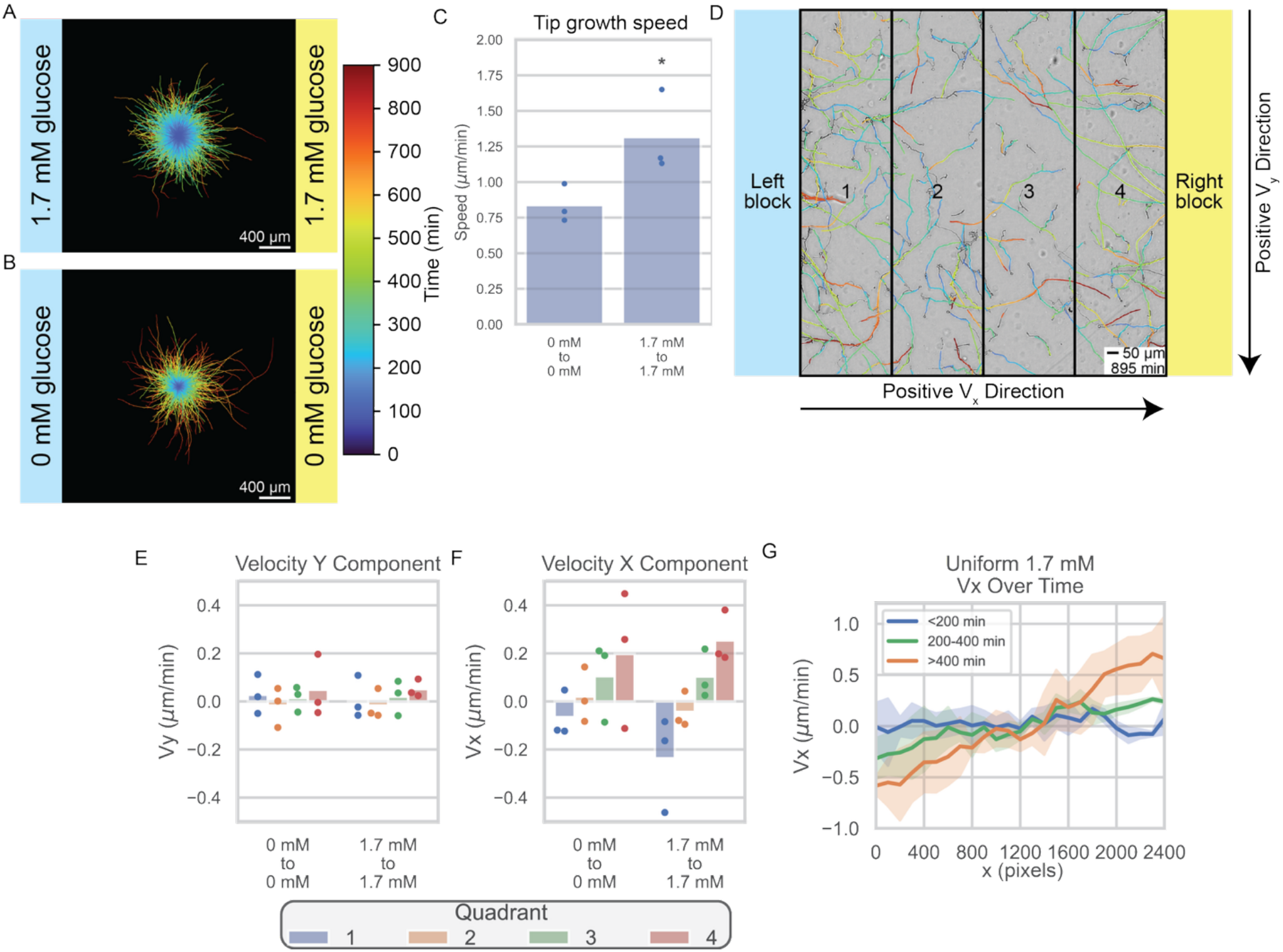
Hyphae have a slight growth preference towards the hydrogel blocks in a uniform gradient. (A-B) Tracks of all hyphal growth in all replicates of a chamber started from a single origin in the center of the image with **(A)** 1.7 mM glucose or **(B)** 0 mM glucose in both the left and right hydrogel blocks. Scale bar is 400 µm. **(C)** Velocity magnitude (i.e., speed) of tip growth in the indicated chamber over the entire time course. **(D)** Tracked hyphal growth in a chamber with 1.7 mM glucose in both the left and right blocks. The left and right blocks are indicated in blue and yellow, respectively. Quadrants 1-4 are indicated on the micrograph with quadrant 1 closest to the left block and quadrant 4 closest to the right block. The direction of positive V_x_ and V_y_ values are indicated by arrows on the bottom and right side of the micrograph, respectively. Scale bar is 50 µm. Color bar indicates the time the growth occurred in **A, B, and D**. **(E-F) (E)** y component of the velocity vector (V_y_), or **(F)** x component of the velocity vector (V_x_) for all hyphal tip velocity measurements in the indicated quadrant of the indicated chamber over the entire time course. **(G)** V_x_ of hyphal tip velocity vectors in the 1.7 mM to 1.7 mM glucose chamber as a function of location in the chamber in pixels for tip velocity measurements taken either in the first 200 min, 200-400 min, or after 400 min. Lines are the average and colored bands are the 90% confidence interval of three biological replicates. Bars are the average and dots are the individual data points of three biological replicates. The data underlying graphs in this figure can be found in Dataset S1.

We first measured the growth speed of tips in the uniform 1.7 mM glucose chamber and uniform 0 mM glucose chamber. As expected, the tip growth speed was 57% faster in the uniform 1.7 mM glucose chamber, where tip growth speed averaged 1.32 µm/min, than in the uniform 0 mM glucose chamber, where tip growth speed averaged 0.84 µm/min (Fig 2C). The maximum tip growth speed in the uniform 1.7 mM glucose chamber was over twice as fast as in the uniform 0 mM glucose chamber, 37 µm/min vs 11 µm/min, respectively (Fig S4A-S4B). There were also significantly more hyphae growing in the uniform 1.7 mM glucose chamber than the uniform 0 mM glucose chamber (Fig S3K).

The velocity of each tip has an x component (V_x_) and a y component (V_y_). We defined x to be the axis parallel to the direction of diffusion from the hydrogel blocks and y to be the axis perpendicular to the direction of diffusion from the hydrogel blocks (Fig 2D). A positive V_y_ indicated growth downward, while a positive V_x_ indicated growth to the right (Fig 2D). We also divided the chamber into four quadrants to observe how tips grow in varying regions of the chamber. Quadrant 1 was closest to the left side, and quadrant 4 was closest to the right side (Fig 2D). The V_y_ had no measurable directional growth bias (p_(condition)_ = 0.9, p_(quadrant)_ = 0.6 by two-way ANOVA) (Fig 2E, S4C, and S4D). In contrast, V_x_ of tip growth exhibited a significant bias towards the hydrogel blocks, particularly in the quadrants closest to each hydrogel block (p_(condition)_ = 0.5, p_(quadrant)_ = 0.005 by two-way ANOVA) (Fig 2F, S4E, and S4F).

To investigate the bias in growth towards the hydrogel blocks more carefully, we measured V_x_ compared to the exact x position of the tip (Fig 2G, S5A, and S5B). In the first 200 min of growth, there was no detectable V_x_ bias. However, when measuring V_x_ at later time points after cells had time to grow, there was a clear bias in growth towards the nearest hydrogel block (Fig 2G). We posit this directional growth bias may be due to a higher concentration of dissolved oxygen in the hydrogel blocks than diffuses through the PDMS coverslip or due to an uncharacterized form of quorum sensing, perhaps to ensure *N. crassa* hyphae grow across as large of a space as possible during early colonization. It was possible to describe the pattern of V_x_ bias in the uniform 1.7 mM glucose and 0 mM glucose chambers as a function of the x position across the chamber using a 3^rd^ order polynomial function (Fig S5A and S5B). Subtracting the calculated expected V_x_ bias using the polynomial from the 1.7 mM glucose chamber from each tip velocity as a function of the tip’s x position eliminated a statistical difference in V_x_ across the four quadrants of the uniform chambers (p_(condition)_ = 0.5, p_(quadrant)_ = 0.8 by two-way ANOVA) (Fig S5C).

### Fungal nutrient chemotropism is optimized for specific nutrient concentrations

If nutrient chemotropism is accomplished when nutrient molecules in the environment activate nutrient sensors in the fungal cell, we would expect nutrient chemotropism to be optimized for specific nutrient concentrations. To test this hypothesis, we generated six concentrations of glucose gradients in the hydrogel block chamber and tracked hyphal growth. In each chamber, the left hydrogel block and the thin liquid film initially contained VMM NH_4_Cl without an added carbon source. The right hydrogel block contained VMM NH_4_Cl with 0.17 mM, 0.56 mM, 1.7 mM, 5.6 mM, 17 mM, or 56 mM glucose. We inoculated the chambers with 3 h germlings and tracked the growth of each fungal cell over time (Fig 3A).

**Fig 3.**
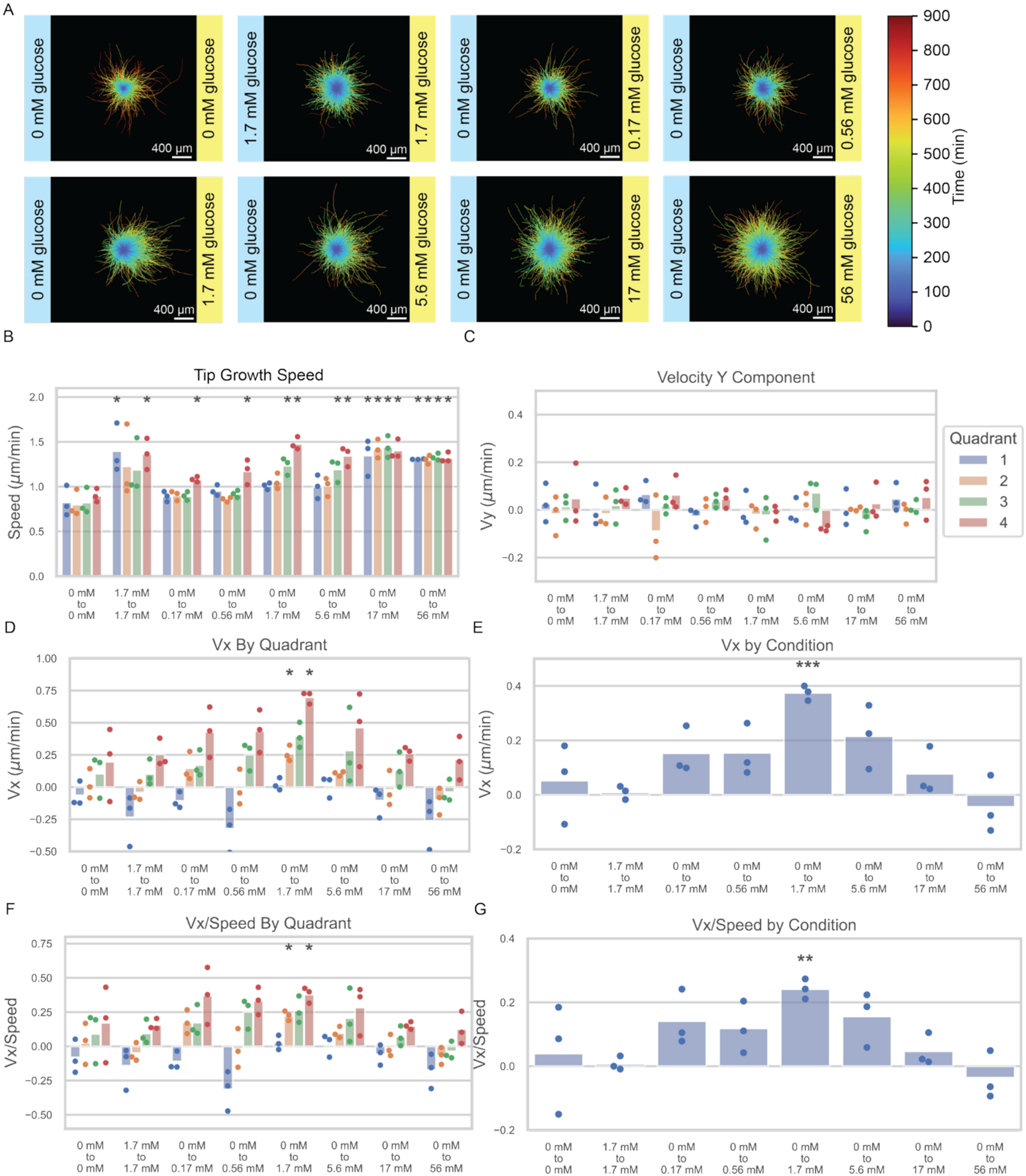
*N. crassa* exhibits chemotropism towards highest glucose concentration in a narrow range of glucose concentrations. **(A)** Tracks of all hyphal growth in all replicates of a chamber started from a single origin in the center of the image with the indicated concentration of glucose in the left (blue) and right (yellow) hydrogel blocks. Scale bar is 400 µm. Color bar indicates the time the growth occurred. **(B-D and F) (B)** Velocity magnitude, **(C)** V_y_, **(D)** V_x_, or **(F)** V_x_/speed for all hyphal tip velocity measurements in the indicated quadrant of the indicated chamber over the entire time course. **(E and G) (E)** V_x_ or **(G)** V_x_/speed for all hyphal tip velocity measurements in the indicated chamber over the time course. Chambers are described with the concentration of glucose in the left block first and right block second (i.e., 0 mM to 1.7 mM indicates 0 mM glucose in the left block and 1.7 mM glucose in the right block). Bars are the average and dots are the individual data points of three biological replicates. \**p_adj_* < 0.1 for the indicated condition relative to **(B)** the same quadrant in the uniform 0 mM glucose chamber, **(C-D and F)** the same quadrant in the uniform 1.7 mM glucose chamber, and **(E and G)** the uniform 1.7 mM glucose chamber as determined by a Student’s *t*-test with a Benjamini-Hochberg multiple hypothesis correction. The data underlying graphs in this figure can be found in Dataset S1.

We first measured the magnitude of the velocity (i.e., speed) of all tip growth. As seen in the uniform glucose concentration chambers, the speed of the tip growth was dependent on the glucose concentration in the chamber (Fig 3B and S6). Tip growth speed averaged 0.9 µm/min in the 0 mM to 0.17 mM glucose chamber and 1.3 µm/min in the 0 mM to 17 mM and 0 mM to 56 mM glucose chambers (Fig 3B and S6). However, the speed of the tip growth in the gradient chambers was dependent on the quadrant of the chamber in which the tip was growing. Tips grew fastest in quadrant four (i.e., closest to the glucose-containing hydrogel block) of the 0 mM to 0.17 mM glucose, 0 mM to 0.56 mM glucose, 0 mM to 1.7 mM glucose, and 0 mM to 5.6 mM glucose chambers (p_adj_ < 0.1, Student’s t-test with Benjamini-Hochberg multiple hypothesis correction) (Fig 3B). This difference in tip growth speed was particularly evident in the 0 mM to 1.7 mM glucose chamber, where tip growth speed ranged from 1.0 µm/min in quadrant one to 1.5 µm/min in quadrant four. There was no detectable difference in tip growth speed across the chamber in the 0 mM to 17 mM glucose or 0 mM to 56 mM glucose gradient chambers (Fig 3B and S6).

To quantify any bias in growth direction, we investigated the x and y components of the velocity vector of each tip. There was no bias in tip growth V_y_ in any of the gradient chambers (p_(condition)_ = 0.9, p_(quadrant)_ = 0.1; two-way ANOVA) (Fig 3C and S7). However, the V_x_ of tip growth exhibited a substantial bias towards higher glucose in the 0 mM to 1.7 mM glucose chamber, in quadrants 2 and 4 (Fig 3D and S8). Because we saw growth bias towards the hydrogel blocks in the uniform 1.7 mM glucose chamber, we accounted for the expected growth towards the left and right side of the chamber in two ways (Fig 2F, 2G, and S5). First, we assessed the statistical significance of V_x_ bias by performing multiple-hypothesis adjusted T-tests between the V_x_ of tips in the gradient condition and the 1.7 mM uniform glucose control by growth quadrant (Fig 3D). We also subtracted the expected V_x_ in a uniform 1.7 mM glucose chamber using the 3^rd^ order polynomial (Fig S5A, S5C, and S5D). Subtracting the expected V_x_ did not change the bias we observed in tip growth V_x_ towards the glucose-containing block in the 0 mM to 1.7 mM glucose gradient chamber (Fig S5C).

We next averaged the tip growth V_x_ over the entire chamber. As expected, the 0 mM to 1.7 mM glucose chamber had significant chemotropism towards the glucose block (Fig 3E). The tip growth V_x_ was not significantly biased towards the glucose-containing block in any of the other gradient chambers (Fig 3E). When we subtracted the expected V_x_ bias towards the hydrogel blocks, we still observed a bias in tip growth V_x_ towards the glucose block only in the 0 mM to 1.7 mM glucose chamber (Fig S5D). Because different glucose concentrations caused *N. crassa* to grow at different speeds, we also measured V_x_ divided by speed to measure the direction of growth. Only tips growing in the 0 mM to 1.7 mM glucose chambers had a significant bias in V_x_ divided by speed (Fig 3F, 3G, and S9). Thus, *N. crassa* exhibits chemotropism towards glucose at a narrow range of glucose concentrations.

### Glucose chemotropism is stimulated by sensing higher concentrations of glucose, not just faster growth where nutrients are available

The simplest hypothesis for why *N. crassa* exhibits glucose chemotropism is that cells grow faster where more glucose is available, so directional growth is primarily due to increased growth in areas with more resources. Alternatively, *N. crassa* cells could detect glucose concentration and actively direct growth towards the highest glucose concentration. To distinguish between these two hypotheses, we used the nonmetabolizable glucose analog 2-deoxyglucose. Because cells cannot grow when 2-deoxyglucose is the only carbon source, we measured *N. crassa* tip growth in a 1.7 mM glucose to 1.7 mM glucose + 0.8 mM 2-deoxyglucose gradient compared to tip growth in a uniform 1.7 mM glucose gradient and tip growth in a 1.7 mM glucose to 2.5 mM glucose gradient (Fig 4A and Movies S5 and S6).

**Fig 4.**
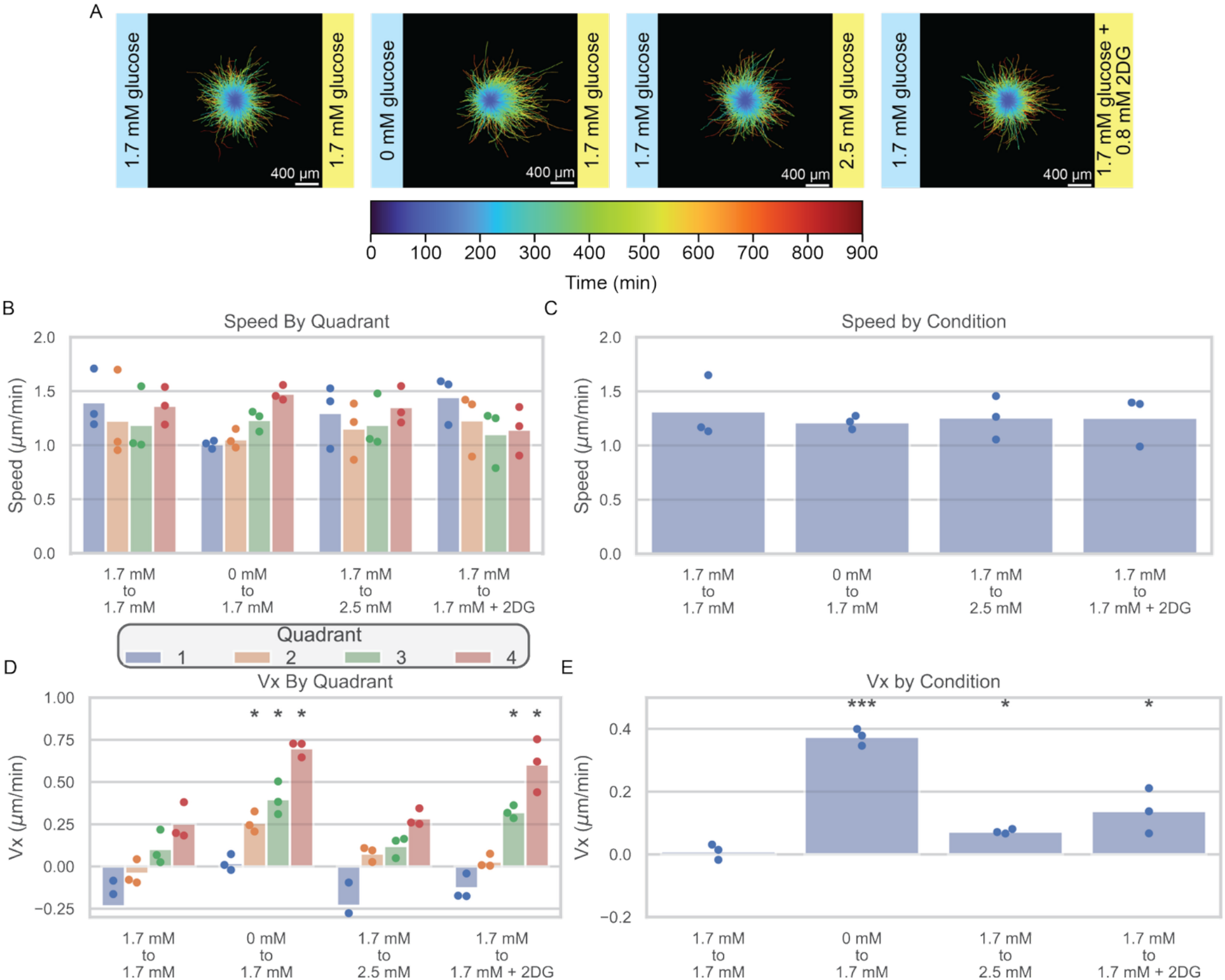
*N. crassa* glucose chemotropism is not simply due to faster growth in regions with more glucose. **(A)** Tracks of all hyphal growth in all replicates of a chamber started from a single origin in the center of the image with the indicated concentration of glucose or 2-deoxyglucose (2DG) in the left (blue) and right (yellow) hydrogel blocks. Scale bar is 400 µm. Color bar indicates the time the growth occurred. **(B)** Velocity magnitude of all hyphal tip velocity measurements in the indicated quadrant of the indicated chamber over the entire time course. **(C)** Velocity magnitude of all hyphal tip velocity measurements across the entire chamber of the entire time course. **(D)** V_x_ of all hyphal tip velocity measurements in the indicated quadrant of the indicated chamber over the entire time course. **(E)** V_x_ of all hyphal tip velocity measurements across the entire chamber of the entire time course. Bars are the average and dots are the individual data points of three biological replicates. Chambers are described with the concentration of glucose and/or whether they have 0.8 mM 2-deoxyglucose (2DG) in the left block first and right block second (i.e., 0 mM to 1.7 mM indicates 0 mM glucose in the left block and 1.7 mM glucose in the right block). \**p_adj_* < 0.1 or \*\*\**p_adj_* < 0.001 for the indicated condition relative to the uniform 1.7 mM glucose chamber as determined by a Student’s *t*-test with a Benjamini-Hochberg multiple hypothesis correction. The data underlying graphs in this figure can be found in Dataset S1.

Because 2-deoxyglucose can inhibit glycolysis [11], we first measured tip growth speed over the four quadrants of the chamber. Unlike in the 0 mM to 1.7 mM glucose chamber, tip growth speed was statistically indistinguishable in 1.7 mM to 2.5 mM glucose and 1.7 mM glucose to 1.7 mM glucose + 0.8 mM 2-deoxyglucose gradients across the four quadrants and when averaged across the entire chamber (Fig 4B, 4C, and S6).

Tip growth V_x_ was significantly biased towards 2-deoxyglucose in the two quadrants closest to the block containing 2-deoxyglucose in the 1.7 mM glucose to 1.7 mM glucose + 0.8 mM 2-deoxyglucose gradient (Fig 4D). However, no individual quadrant of the 1.7 mM to 2.5 mM glucose chamber had statistically increased tip growth V_x_ compared to the same quadrant in the uniform 1.7 mM glucose chamber (Fig 4D). When averaging tip growth V_x_ across the entire chambers, both conditions had a significant tip growth V_x_ bias towards the block with more glucose or 2-deoxyglucose (Fig 4E, S8H, and S8I). These data showed glucose chemotropism is due, at least in part, to sensing higher glucose concentrations, not merely due to faster growth in areas with more glucose.

### Fungal chemotropism improves over time and as cells increase in length

The 0 mM to 1.7 mM gradient would average an increase in glucose concentration of only 0.85 µM/µm across a perfectly linear gradient. Thus, in a conidium approximately 6 µm in diameter, a cell would only experience a change in glucose concentration of approximately 5.1 µM from one side of the conidium to the other. While there is evidence that *N. crassa* can sense and respond to sugars at concentrations as low as 10 nM [12], fungal glucose sensors have been primarily studied at glucose concentrations in the hundreds of µM to single mM range [13–16]. The relatively small difference in glucose concentration that a conidium or short hyphae would experience in our experiments led us to hypothesize that fungal hyphae may integrate information about the glucose gradient over time, space, or both.

To test this hypothesis, we first asked whether the directional bias in the tip growth V_x_ altered over the course of the experiment. There was not a significant directional bias in the V_x_ of the tip growth in hyphae growing in the uniform 1.7 mM glucose chamber at any point in the experiment. In the 0 mM to 1.7 mM glucose chamber, there was no directional bias in tip growth V_x_ in the first 200 min, but the bias in V_x_ towards the glucose-containing hydrogel block increased from 200 min to 400 min (Fig 5A). When we measured tip growth only after 400 min, the directional bias towards the glucose-containing hydrogel block was 62% stronger in the 0 mM to 1.7 mM glucose chamber than when measuring tip growth over the entire experiment (Fig 3E and 5B). Intriguingly, when only measuring tip growth after 400 min, tip growth in the 0 mM to 5.6 mM glucose chamber was also significantly biased towards the glucose-containing hydrogel block (Fig 5B).

**Fig 5.**
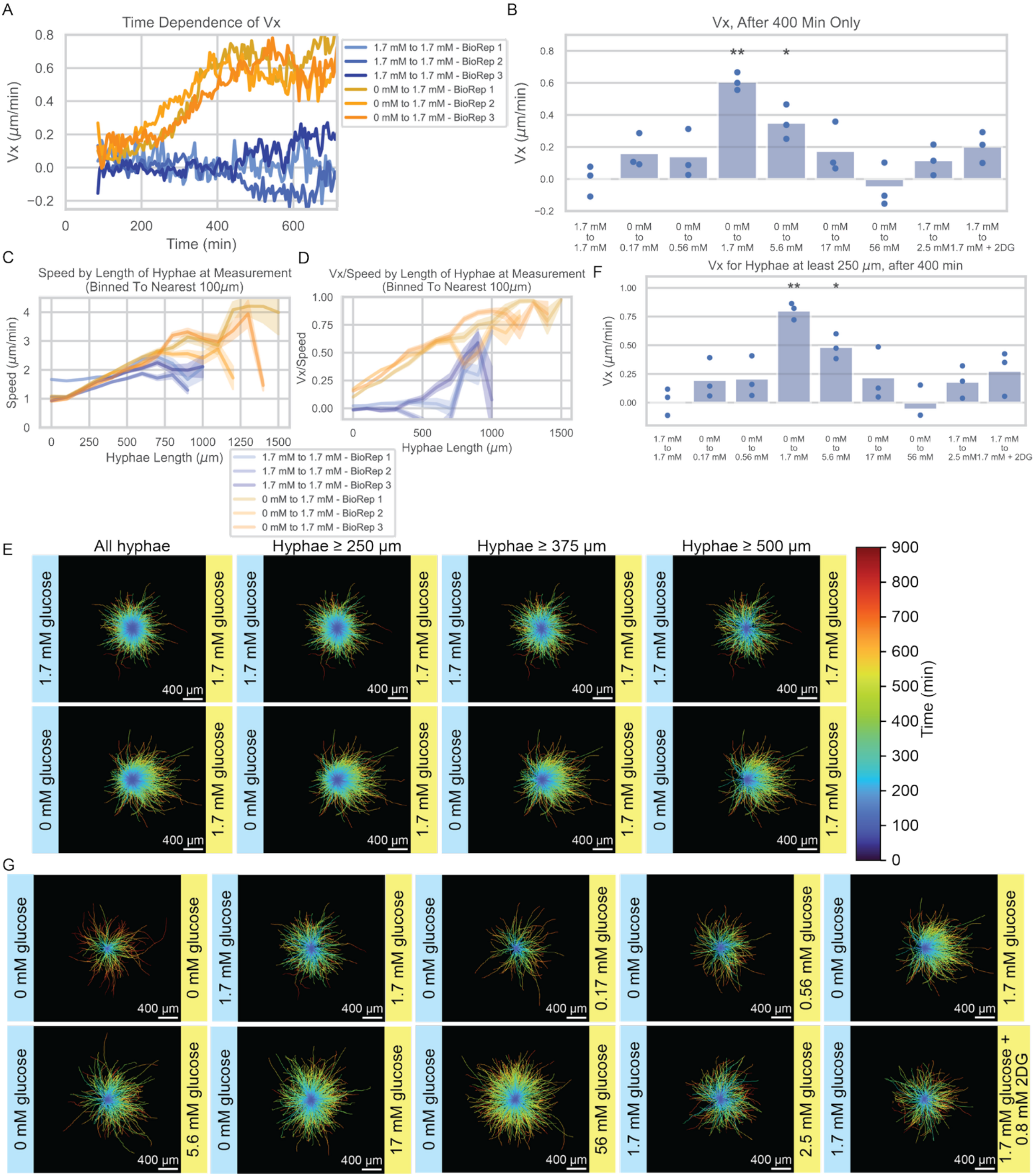
*N. crassa* glucose chemotropism increases over time and as the hyphae get longer. **(A)** V_x_ for all hyphal tip velocity measurements in the indicated chamber at the indicated time. Each line is the data from a single biological replicate. **(B)** V_x_ for all hyphal tip velocity measurements in the indicated chamber for all times after 400 min. Bars are the average and dots are the individual data points of three biological replicates. **(C-D) (C)** Speed or **(D)** V_x_ divided by the speed of all hyphal tip velocity measurements in the entire chamber as a function of the length of the hypha binned to the nearest 100 µm at the time the tip velocity measurement was taken. Lines are the averages of tip measurements for each of three biological replicates. Colored bands are standard error of the mean for the tip measurements in each biological replicate. **(E)** Tracks of all hyphae or of hyphae that reach at least the indicated lengths in all replicates of the 1.7 mM to 1.7 mM or 0 mM to 1.7 mM glucose chambers started from a single origin in the center of the image. Scale bar is 400 µm. Color bar indicates the time the growth occurred. **(F)** V_x_ for all hyphal tip velocity measurements in the indicated chamber for hyphae at least 250 µm long at all times after 400 min. Bars are the average and dots are the individual data points of three biological replicates. **(G)** Tracks of hyphae that reach at least 500 µm in all replicates of a chamber started from a single origin in the center of the image with the indicated concentration of glucose in the left (blue) and right (yellow) hydrogel blocks. Scale bar is 400 µm. Color bar indicates the time the growth occurred. Chambers are described with the concentration of glucose and/or whether they have 0.8 mM 2-deoxyglucose (2-DG) in the left block first and right block second (i.e., 0 mM to 1.7 mM indicates 0 mM glucose in the left block and 1.7 mM glucose in the right block). \**p_adj_* < 0.1 or \*\**p_adj_* < 0.01 for the indicated condition relative to the uniform 1.7 mM glucose chamber as determined by a Student’s *t*-test with a Benjamini-Hochberg multiple hypothesis correction. The data underlying graphs in this figure can be found in Dataset S1.

The increase in V_x_ bias over time could arise in multiple ways. Possibly the longer the hyphae grow, the better they are at detecting the gradient and the more accurately they orient towards it. However, longer hyphae have more surface area over which to import nutrients and water, so we expected that longer hyphae would grow faster than shorter hyphae. Thus, increasing V_x_ bias over time might simply reflect that increased speed over time. Indeed, in both the uniform 1.7 mM glucose and 0 mM to 1.7 mM glucose chambers, the speed of the tip growth increased as the hyphal length increased (Fig 5C). The level of noise increased for hyphae over 700 µm because the number of hyphae this long was very small (Fig 5C). To remove the effect of hyphal length on speed, we analyzed each tip’s V_x_/speed in comparison to hyphal length. In the uniform 1.7 mM glucose chamber, hyphal length did not have a significant effect on the directional bias of tip growth (Fig 5D and 5E and Movie S7). In contrast, the directional bias of tip growth V_x_/speed in the 0 mM to 1.7 mM glucose chamber towards glucose increased as hyphae increase in length from 0 µm to approximately 700 µm (Fig 5D and 5E and Movie S8).

Very few hyphae were observed at greater than 700 µm in length. Thus, high variance both within and between biological replicates made further interpretation difficult, but the trend may continue with longer hyphae. These data show that greater length was associated with a stronger directional bias towards a glucose gradient. When we filtered our data to only include the tip growth V_x_ of hyphae at least 250 µm long after 400 min, the tip growth V_x_ in the 0 mM to 1.7 mM glucose and 0 mM to 5.6 mM gradients increased by at least 32% compared to all tip growth after 400 min (Fig 5B, 5F, and 5G).

To our surprise, the direction bias of tip growth after 400 min and for hyphae at least 250 µm after 400 min in the 1.7 mM glucose to 1.7 mM glucose + 0.8 mM 2-deoxyglucose chamber was not significantly different than that of growth in the uniform 1.7 mM glucose chamber (Fig 5B and 5F). An examination of V_x_ in the 1.7 mM glucose to 1.7 mM glucose + 0.8 mM 2-deoxyglucose chamber over time, showed that unlike in the 0 mM to 1.7 mM glucose chamber, V_x_ bias towards the right did not increase over time (Fig S10A and Movies S9 and S10).

Correspondingly, while the speed of tip growth in the 1.7 mM glucose to 1.7 mM glucose + 0.8 mM 2-deoxyglucose chamber increased as hyphae increase in length, the V_x_/speed of tip growth compared to the length of the hyphae was indistinguishable from that of the uniform 1.7 mM glucose chamber (Fig S10B-S10D). These data suggest that longer cells and longer exposure are not associated with a stronger directional bias towards a 2-deoxyglucose gradient.

### Glucose chemotropism is accomplished through a combination of initial growth up the glucose gradient, branching towards higher glucose concentrations, increased growth speed when growing up the glucose gradient, and turning towards higher glucose concentrations

Given that chemotropism is not simply due to more growth where more glucose is available, we hypothesized that more hyphae must be growing toward the right, where the hydrogel containing the higher concentration of glucose or 2-deoxyglucose was located, than toward the left in conditions exhibiting chemotropism. To test this, we evaluated the growth of entire hyphae instead of looking exclusively at tip growth and averaged the direction of growth over each hypha. We then asked whether the growth direction was primarily towards the right, left, up, or down and compared the fraction of hyphae with a tip displacement towards the left to those growing towards the right (Fig 6A). In a condition with no chemotropism, we would expect 25% of the hyphae to grow in each direction. Indeed, in the uniform 1.7 mM glucose condition, the fraction of hyphae with a tip displacement towards the right and left were indistinguishable from random growth (Fig 6B). In contrast, 36% and 30% of hyphae grew towards the right in the 0 mM glucose to 1.7 mM glucose gradient and the 1.7 mM glucose to 1.7 mM glucose + 0.8 mM 2-deoxyglucose gradient, respectively, while only 16% and 20% of hyphae grew towards the left, respectively (Fig 6B).

**Fig 6.**
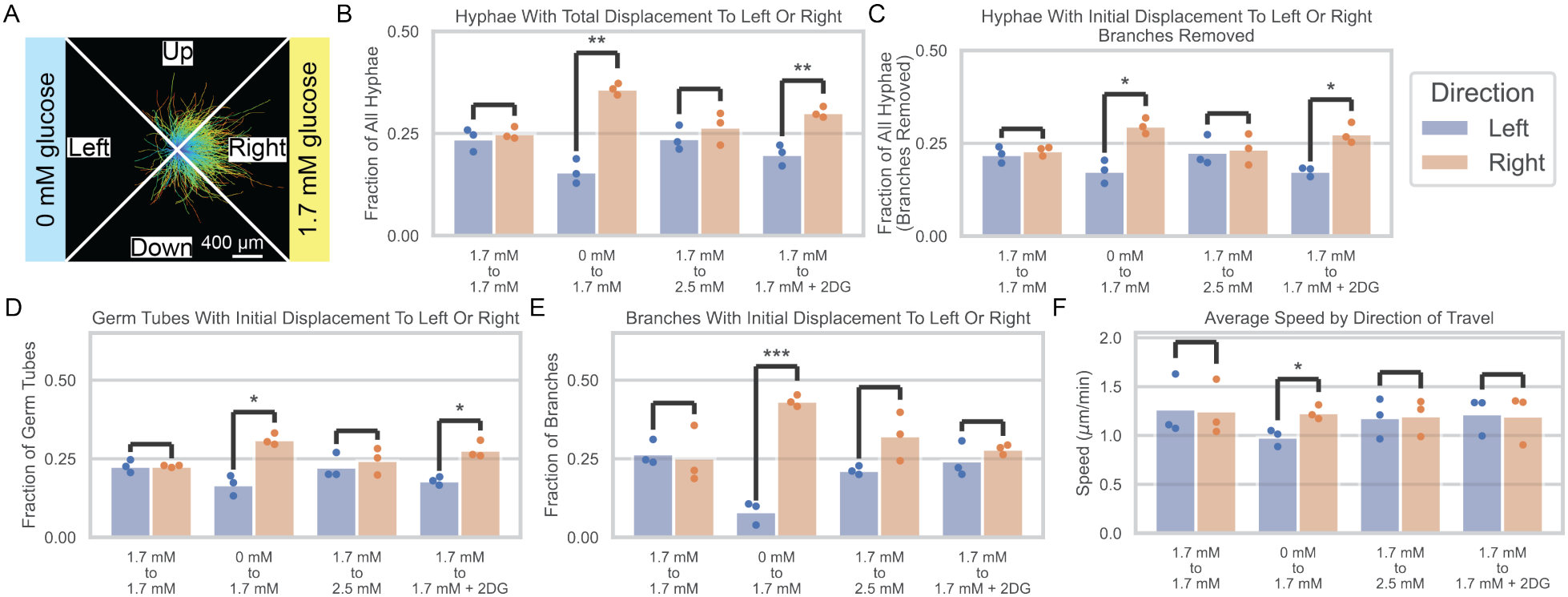
*N. crassa* chemotropism is due to a combination of initial growth direction, branching direction, and the speed of hyphal growth. (A) We divided hyphal growth directions into four quadrants: up, down, right, and left. Twenty-five percent of hyphae will grow in each direction if no directional bias exists. **(B)** Fraction of hyphae with a tip displacement towards the left or right over the course of their growth in the indicated chambers. **(C)** Fraction of hyphae whose tip moves to the left or right between the first and fifth frames of their growth that were not classified as branches. **(D)** Fraction of germ tubes whose tip moves to the left or right between the first and fifth frames of their growth. **(E)** Fraction of hyphal branches whose tip moves to the left or right between the first and fifth frames of their growth. **(F)** Average speed of hyphal growth over the growth period of the hypha if its total displacement is towards the right or left. Bars are the average and dots are the individual data points of three biological replicates. Chambers are described with the concentration of glucose and/or whether they contain 0.8 mM 2-deoxyglucose (2DG) in the left block first and right block second (i.e., 0 mM to 1.7 mM indicates 0 mM glucose in the left block and 1.7 mM glucose in the right block). \**p_adj_* < 0.1, \*\**p_adj_* < 0.01, or \*\*\**p_adj_* < 0.001 as determined by Student’s *t*-test with a Benjamini-Hochberg multiple hypothesis correction. A bracket over two bars without any stars indicates the comparison was not statistically significant. The data underlying graphs in this figure can be found in Dataset S1.

We hypothesized hyphae directing growth towards the right was accomplished through four mechanisms: (1) hyphae initiating growth towards higher glucose concentrations, (2) hyphae branching towards higher glucose concentrations, (3) hyphae growing faster towards higher glucose concentrations, and (4) hyphae turning towards higher glucose concentrations. We tested each of these possibilities by evaluating the growth of entire hyphae.

To test whether hyphae had a bias in the direction of growth initiation or whether they only “found” the highest glucose concentration after a period of growth in the glucose gradient, we measured the tip displacement of hyphae in the first 20 minutes of each hypha’s measured growth. One caveat to this analysis is that while our image processing code was fairly accurate at distinguishing new hyphal growth, continued hyphal growth, and hyphal branches, it occasionally split long hyphae into several shorter hyphae (Fig S2), so some of the instances that we categorized as growth initiation may be due to continued growth of a longer hypha.

Initial hyphal growth could either be germination from a spore, a germling growing when the experiment began, or a branching event. Because branch initiation would occur from hyphae already growing in the chamber, we first filtered out all initial growth tagged as a branch by our code. Approximately 60% to 70% more hyphae initiated growth to the right than the left in both the 0 mM to 1.7 mM glucose and 1.7 mM glucose to 1.7 mM glucose + 0.8 mM 2-deoxyglucose chambers (Fig 6C). We did not detect a difference in growth initiation direction in either the uniform 1.7 mM glucose or the 1.7 mM to 2.5 mM glucose chambers (Fig 6C). We further filtered our data to only measure the initial displacement of germ tubes germinating from spores. We observed a similar trend of 86% and 54% more germ tube growth initiation to the right than the left in the 0 mM to 1.7 mM glucose and 1.7 mM glucose to 1.7 mM glucose + 0.8 mM 2-deoxyglucose chambers, respectively (Fig 6D).

Hyphae branch as they are growing either when a tip splits into two tips (apical branching) or when a new tip forms from the side of a growing hypha (lateral branching). During both apical and lateral branching, information about the gradient direction would already be available to the parent hypha. More than five times as many branches initiated to the right than to the left in the 0 mM to 1.7 mM glucose chamber (Fig 6E). However, the difference in branch initiation direction in the 1.7 mM glucose to 1.7 mM glucose + 0.8 mM 2-deoxyglucose chamber was not statistically significant (Fig 6E).

Although chemotropism towards 2-deoxyglucose suggested that faster growth in regions with more glucose was not the sole reason hyphae exhibited chemotropism, we hypothesized that it might play a role. Indeed, in the 0 mM to 1.7 mM glucose chamber, hyphae growing towards the right had an average speed of 1.2 µm/min, while hyphae growing towards the left only grew at 0.9 µm/min (Fig 6F). Differences in growth speed based on hyphal growth direction did not exist in the uniform 1.7 mM glucose, 1.7 mM to 2.5 mM glucose, or the 1.7 mM glucose to 1.7 mM glucose + 0.8 mM 2-deoxyglucose chambers (Fig 6F).

The final mechanism we predicted may play a role in glucose chemotropism was hyphal turns towards glucose. We classified turns as either right turns or left turns based on whether the turn would alter the hyphal trajectory to be closer to parallel or antiparallel to the glucose gradient, respectively (Fig 7A). We measured hyphal turns by comparing the hyphal trajectory in the first five frames (20 min) of that hypha’s growth to the last five frames of that hypha’s growth.

**Fig 7.**
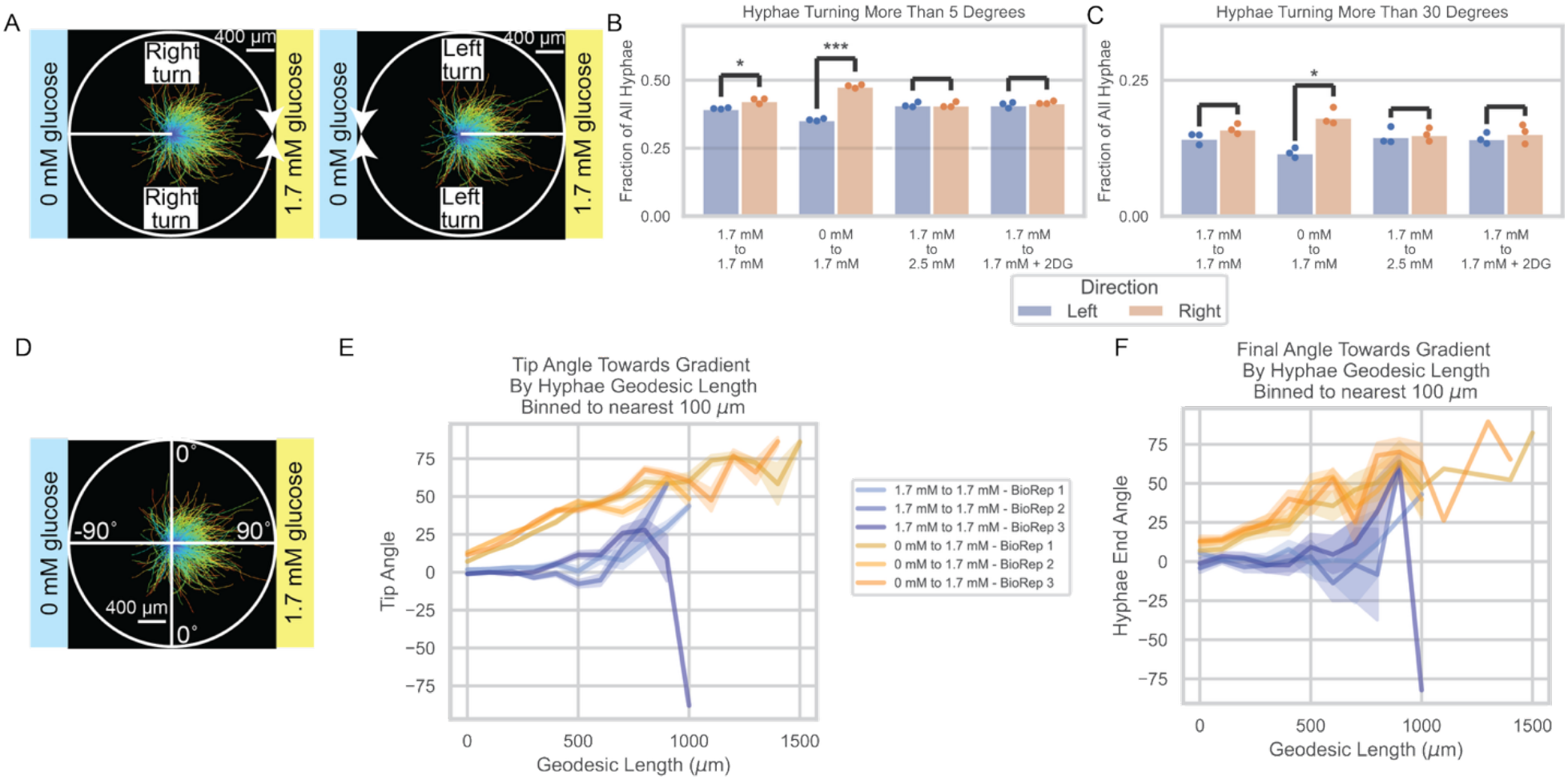
*N. crassa* chemotropism is due to hyphae turning up the glucose gradient, especially for longer hyphae later in their growth. (A) We measured hyphal turns by comparing the trajectory of each hypha in the first five frames (20 min) of its growth to the last five frames (20 min) of its growth. We classified right or left turns such that the hyphal trajectory turned closer to parallel or antiparallel to the direction of the highest sugar concentration, respectively. **(B-C)** Fraction of all hyphae that turned at least **(B)** five or **(C)** 30 degrees to the right or left. \**p_adj_* < 0.1 or \*\*\**p_adj_* < 0.001 as determined by Student’s *t*-test with a Benjamini-Hochberg multiple hypothesis correction. A bracket over two bars without any stars indicates the comparison was not statistically significant. **(D)** We measured the angle of hyphae and tips by determining the trajectory between the final frame and penultimate frame for hyphae, or the current frame and the previous frame for tips. We defined 0° to be hyphae growing perpendicular to the gradient. Hyphae growing parallel or antiparallel to the increasing glucose gradient were defined as 90° or -90°, respectively. **(E)** Angle of the tip growth as a function of the geodesic length (i.e., straight line from the hyphal origin to the location of final growth) of the hyphae at the point of the tip angle measurement. **(F)** The final angle of hyphal growth as a function of the hyphal geodesic length. Lines are the data for each of the three biological replicates and bands are standard error of the mean for all **(E)** tips or **(F)** hyphae in that biological replicate. Chambers are described with the concentration of glucose and/or whether 0.8 mM 2-deoxyglucose (2DG) is present in the left block first and right block second (i.e., 0 mM to 1.7 mM indicates 0 mM glucose in the left block and 1.7 mM glucose in the right block). The data underlying graphs in this figure can be found in Dataset S1.

Many hyphae did not turn at all, so we first filtered our hyphae for those that turned by at least 5° in either direction. In the 0 mM to 1.7 mM glucose chamber, 48% of hyphae turned at least 5° to the right, while only 35% turned at least 5° to the left (Fig 7B). There was no difference in the fraction of hyphae turning at least 5° to the right versus left in either the 1.7 mM to 2.5 mM glucose or the 1.7 mM glucose to 1.7 mM glucose + 0.8 mM 2-deoxyglucose chambers. However, there was a slight statistically significant difference in hyphae turning at least 5° towards the right (43% of hyphae) versus left (40% of hyphae) in the uniform 1.7 mM glucose chamber (Fig 7B).

There were a number of hyphae that made wide sweeping turns significantly larger than 5° (Fig 5G), so we also filtered for hyphae that turned at least 30° in either direction. Eighteen percent of hyphae exposed to the 0 mM to 1.7 mM glucose gradient turned at least 30° to the right versus only 12% that turned at least 30° to the left (Fig 7C). Approximately 15% of hyphae turned at least 30° to both the right and the left in the uniform 1.7 mM glucose, 1.7 mM to 2.5 mM glucose, and 1.7 mM glucose to 1.7 mM glucose + 0.8 % 2-deoxyglucose chambers (Fig 7C).

Given that the bias in tip growth V_x_ towards higher glucose concentration got stronger over time and as hyphae grew longer (Fig 5), we hypothesized hyphal turns towards higher glucose would increase with hyphal length. To test this hypothesis, we compared the tip angle to the geodesic length of the hypha (i.e., the length of a straight line from the growth origin to the tip location) over the hyphal growth. We set hyphal trajectories perpendicular to the glucose gradient at 0°, trajectories parallel to the glucose gradient at 90°, and trajectories antiparallel to the glucose gradient at -90° (Fig 7D). For hyphae experiencing the 0 mM to 1.7 mM glucose gradient, as the geodesic length increased from 0 µm to 800 µm, the average tip angle increased from 10° to 68°, suggesting turning angle does increase with hyphal length (Fig 7E). A similar increase in tip angle did not exist for hyphae growing in the uniform 1.7 mM glucose gradient. Commensurate with this result, the final angle of hyphae increased as the hyphal geodesic length increased in the 0 mM to 1.7 mM gradient but not the uniform 1.7 mM glucose gradient (Fig 7F). Because the number of hyphae with long geodesic lengths was much lower than those with shorter geodesic lengths, the noise increased as the geodesic length increased.

To look more deeply into how hyphae turned towards the glucose gradient, we analyzed the rate of turning as a function of geodesic length for the subpopulation of hyphae that turned at least 5 degrees up a 0 mM to 1.7 mM glucose gradient (Fig S11A). Notably, the change from initial to final tip angle increased from 5° to 33° as the geodesic length of the hypha increased from 0 µm to 300 µm, then leveled off (Fig S11A). That is, starting at very short hyphae, up to hyphae reaching 300 µm from their origin, every increase in length resulted in a stronger average turn towards the gradient. These results suggest either that as the hyphae lengthens, information about the glucose gradient is integrated over the length the hypha, information about the gradient is integrated over a timeframe that corresponds to approximately 300 µm of growth, or that a turn towards the gradient occurs in small incremental turns that continue to aggregate to a larger turn over distances up to 300 µm.

If information about the gradient is integrated over the length of a hyphae, we would expect hyphae growing perpendicular to the glucose gradient would make less accurate turns than other hyphae. This is because as hyphae growing perpendicular to the glucose gradient increase in length, they would uniformly sense the same glucose concentration across the entire cell. Conversely, as hyphae grow at an angle closer to parallel or antiparallel to the gradient, the difference in glucose concentration at the hyphal origin and the hyphal tip gets larger. An alternative possibility is that hyphae growing perpendicular to the gradient could be the most accurate at turning towards glucose because a turn to the right or the left would alter the glucose concentration at the tip of a perpendicular hypha more than a turn to the right or left would alter the glucose concentration for a hypha growing parallel or antiparallel to the glucose gradient.

To test these hypotheses, we measured the change in tip angle as compared to the starting angle of the hypha for all hyphae at least 100 µm long. For hyphae in both the 0 mM to 1.7 mM glucose and uniform 1.7 mM glucose chambers, the closer an initial hyphal trajectory was to parallel to the glucose gradient, the more likely it was to turn to the left and vice versa (Fig S11B). However, for hyphae whose starting trajectory was between -30° and 30°, there was no turning bias for hyphae experiencing the uniform 1.7 mM condition (average +1.1°), while hyphae experiencing the 0 mM to 1.7 mM glucose gradient were more likely to turn to the right (average +15.1°) (Fig S11B). These data are more consistent with glucose sensing at the tip than a model in which glucose concentration is compared along the length of the hyphae.

Together, these data suggest that glucose chemotropism is accomplished through a combination of initial growth towards higher glucose, branching toward higher glucose, faster growth towards higher glucose, and turning towards higher glucose. Initial growth was strongly responsive to the glucose analog 2-deoxyglucose indicating a role for molecular sensing early in colony development from conidia. Branching, growth acceleration, and turning rates were only influenced by glucose gradients with statistical significance.

## DISCUSSION

To survive in heterogeneous nutrient environments, fungal cells seek out nutrients by growing towards regions of higher nutrient concentration. We developed a microscopy chamber to follow fungal growth in an inhomogeneous nutrient environment and image processing code to track hyphal growth after a relatively dense inoculation. Although we used this chamber and code to investigate *N. crassa* glucose chemotropism, it could be used to study the growth patterns of any filamentous organism in any soluble chemical gradient.

Our data suggest fungal chemotropism utilizes glucose sensing rather than simply emerging from faster growth in regions with more nutrients. We demonstrated this via fungal chemotropism towards 2-deoxyglucose (Fig 4). Additionally, *N. crassa* chemotropism only occurred in a very narrow range of glucose concentrations, which is consistent with glucose sensors or transporters with narrow ranges of glucose affinity (Fig 3). It is likely that both the absolute glucose concentration and the glucose gradient concentration are critical in defining the chemotropic “sweet spot”. Consistent with this supposition, in a 0 mM to 1.7 mM glucose chamber, despite an approximately linear gradient of 0.85 µM/µm (Fig 1B), chemotropism was strongest on the right side of the chamber where the absolute glucose concentration was higher (Fig 3D and 3F).

### Physiological mechanisms of glucose chemotropism

The detailed analysis of hyphal growth our code enabled allowed us to identify four physiological mechanisms that result in glucose chemotropism (Fig 8). (1) Hyphae initiate growth in the direction of highest glucose concentration (Fig 8A). (2) Hyphae branch in the direction of highest glucose concentration. (3) Hyphae turn towards highest glucose concentration. (4) Hyphae grow faster when growing towards higher glucose concentration (Fig 8B). Growth bias towards glucose increased over time (Fig 5), at least in part, due to larger turning angles towards glucose as cells increased in length (Fig 7E and 7F). These data suggest either that fungi may integrate information gathered from the environment over time or that improved chemotropism as cells grow longer is an emergent property of fungal growth.

**Fig 8.**
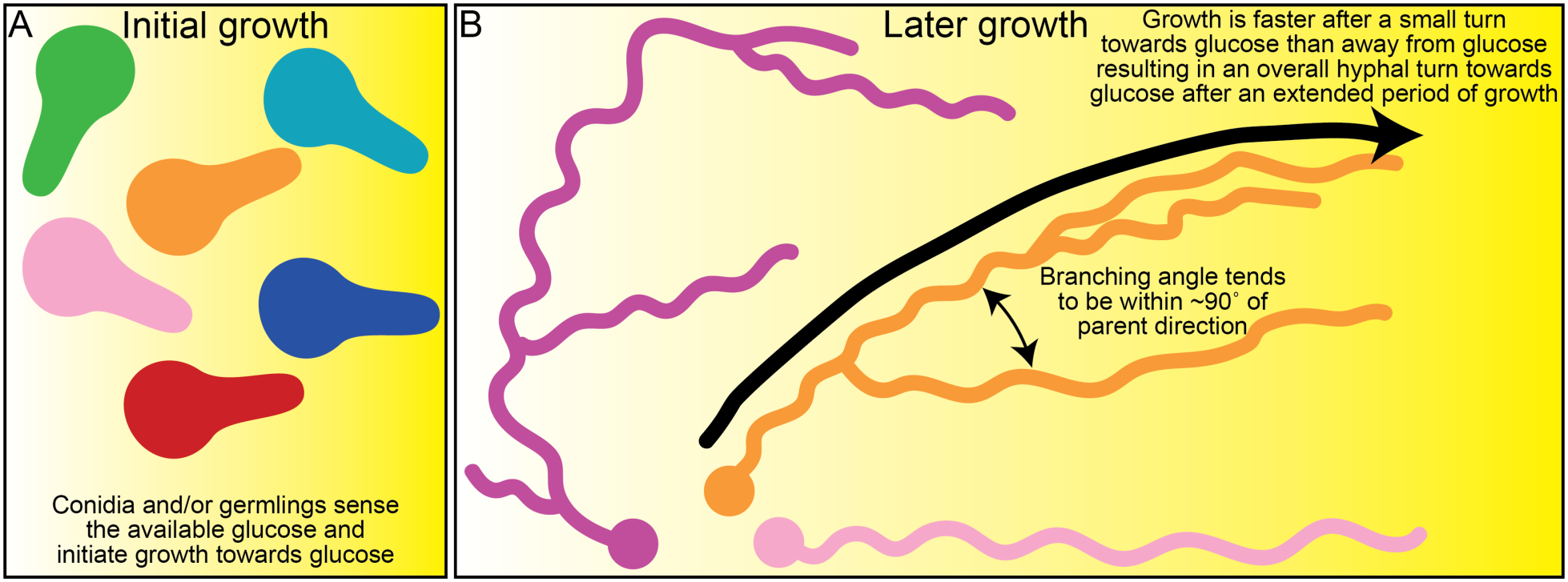
Models for physiological mechanisms of fungal chemotropism. **(A)** During initial growth during or shortly after germination, fungi sense glucose using molecular sensors and orient growth towards higher glucose concentrations. **(B)** At later points in hyphal growth, chemotropism is accomplished through a combination of turning towards glucose, branching towards glucose, and faster growth towards glucose. Longer hyphae are better at growing towards glucose than shorter hyphae. Two models are consistent with our data. (1) Turning, branching, and faster growth towards glucose could be accomplished through molecular sensing of glucose concentrations leading to polarization of the Spitzenkörper and polarisome towards glucose. Information about glucose concentration could be integrated across the length of the hypha, resulting in a larger difference between the glucose concentration at the tip and other regions of the cell. (2) Turning and branching towards glucose could be an emergent property of fungal growth. *N. crassa* cells follow a meandering pattern [17]. Since hyphae grow faster when growing up a glucose gradient, it is possible that growth after every jitter towards glucose is faster (and, thus, creates a longer hyphal region) than growth after every jitter away from glucose. Over time, this pattern would turn hyphae towards glucose. Since *N. crassa* branching occurs at constant intervals and within ∼90° of the parent hyphal direction, branching events would also occur towards glucose [22, 24]. Fungal chemotropism could also be accomplished through a combination of Models 1 and 2 where turning is an emergent property and branching is regulated through molecular sensing or vice versa. Yellow gradient indicates chemical gradient. Circles in **(B)** are spore origins. Cartoons not to scale.

Fungal chemotropism towards 2-deoxyglucose suggests *N. crassa* senses glucose and actively grows towards it, rather than simply growing faster in regions with more glucose. Hyphae initiate growth towards higher 2-deoxyglucose concentrations (Fig 6C and 6D). However, we did not see evidence that hyphae turn towards 2-deoxyglucose, branch toward 2-deoxyglucose, or grow faster when growing towards 2-deoxyglucose (Fig 6E, 6F, and 7). We cannot rule out the possibility that turning, branching, or increased growth speed would occur at a different concentration of 2-deoxyglucose than the one we analyzed here. However, if this is not the case, we have two possible hypotheses for why our data only showed statistically significant bias towards 2-deoxyglucose gradients during initial hyphal growth.

One possible model is that initial directional growth is accomplished through active molecular sensing of glucose concentrations while chemotropism at later times of hyphal growth is an emergent property of fungal colony development due to random turns followed by faster growth and more branching in areas where energy-providing nutrients are more abundant. *N. crassa* hyphae follow a meandering trajectory of small turns, driven, presumably, by small transverse oscillations of the Spitzenkörper, which partially colocalizes with the polarisome [17–19]. Thus, hyphae may be prone to turning at a rate unrelated to the surrounding glucose gradient direction (Fig S11B). When hyphae turn towards higher glucose but not 2-deoxyglucose, they grow faster (Fig 6F). Thus, every time a hypha jitters towards glucose, it could become longer faster, contributing to chemotropism and generating the wide, sweeping turns towards the right seen in the longer hyphae in the 0 mM to 1.7 mM glucose gradient but not in the 1.7 mM glucose to 1.7 mM glucose + 0.8 mM 2-deoxyglucose gradient (Fig 5G). Our data does not rule out the possibility that hyphae are more likely to make small turns towards glucose than away from it. However, because we were focused on measuring chemotropism over long time periods and distances in this study, our imaging frequency and magnification was not high enough and our code was not optimized to distinguish between turns regulated by sensing versus an emergent property of meandering during hyphal growth in a heterogeneous environment. It will be the role of future studies to distinguish between these possibilities.

Hyphal branching can either be apical, when a tip splits into two new tips, or lateral, where a branch forms from the side of a growing hypha. Both forms of branching require new polarity to form. Fungal tips have a vesical organizing center, known as the Spitzenkörper, which directs the polarity of tip growth [19–21]. To initiate apical branching, the Spitzenkörper dissolves and then reforms into two Spitzenkörpers that each direct growth of a new tip [22, 23]. The initiation of lateral branching occurs when a new Spitzenkörper forms behind the hyphal tip [22]. While it is plausible, or perhaps even likely, that cells actively direct the polarity of branches, it is also possible that branching towards glucose is an emergent property of fungal branch formation. *N. crassa* branches form at uniform distances along hyphae regardless of growth speed and nutrient concentration [24]. Branch direction tends to be within 90° of the parent hyphal direction [22]. Thus, increased growth speed would also result in more branches when a hypha grows in that direction and eventually more hyphal mass towards higher nutrients.

Another possibility is that branching, turning, and/or growth speed are accomplished through active molecular sensing of glucose, but that we do not detect branching, turning, and/or increased growth speed towards 2-deoxyglucose because differences in the cellular response to glucose and 2-deoxyglucose alter the mechanisms of chemotropism towards these two molecules. In the model yeast *Saccharomyces cerevisiae*, 2-deoxyglucose reduces expression and increases endocytosis of glucose transporters, causing cells to starve [25]. Unlike in a glucose gradient, 2-deoxyglucose gradient detection did not improve as cells increased in length or experienced the gradient for longer (Fig S10). It is possible *N. crassa* cells initially detected the 2-deoxyglucose gradient using either plasma membrane or intracellular receptors causing initial growth towards 2-deoxyglucose. Continued exposure to 2-deoxyglucose may have caused endocytosis of glucose transporters or receptors, reducing 2-deoxyglucose gradient detection.

### Aspects of nutrient chemotropism are regulated by molecular sensors

Any glucose sensing that results in chemotropism must be accomplished through molecular sensors. A number of plasma membrane-bound glucose sensors have been identified in fungi. These include the Gpr class of G protein coupled receptors, which were originally identified in *S. cerevisiae* [26–28]. Orthologs with demonstrated or potential roles in glucose sensing have been identified in a number of additional fungi, including *N. crassa* [29], *Aspergillus nidulans* [30], and the food contaminant *Aspergillus ochraceus* [31]. Two genes with homology to sugar transporters, *SNF3* and *RGT2*, act as glucose sensors in *S. cerevisiae* [13]. RCO-3, which is homologous to Snf3 and Rgt2, plays a role in glucose sensing in *N. crassa* [32, 33]. However, these glucose sensors all sense extracellular glucose concentrations. *N. crassa* hyphae initiated growth towards 0.8 mM 2-deoxyglucose over a uniform background of 1.7 mM glucose but not towards 0.8 mM glucose over a uniform background of 1.7 mM glucose (Fig 6C and 6D). It is thought that 2-deoxyglucose is sensed through the same pathways as glucose, suggesting this difference in directional growth is not caused due to different molecular sensors. However, while both glucose and 2-deoxyglucose are phosphorylated by hexokinases, glucose-6-phosphate proceeds through glycolysis, while 2-deoxyglucose-6-phosphate cannot [11], leading to an accumulation of intracellular 2-deoxyglucose-6-phosphate. Hyphal displacement towards 2-deoxyglucose but not glucose over a background concentration of glucose may suggest that at least some aspect of *N. crassa* chemotropism is accomplished through sensing intracellular glucose-6-phosphate levels, rather than extracellular glucose.

Prior studies in *F. oxysporum* and *V. dahlia* have implicated MAP kinase cascades in glucose chemotropism [7, 8], providing strong evidence for molecular sensing in glucose chemotropism. While a similar role has not been identified for MAP kinase cascades in glucose chemotropism in *N. crassa*, hyphal growth initiation towards glucose and 2-deoxyglucose require the cell to orient the Spitzenkörper and polarisome in a particular direction. We posit that glucose or glucose-6-phosphate sensors may be critical for orienting the Spitzenkörper and polarisome to direct the cell to grow towards the highest glucose concentration. It will be the role of future studies to identify the intracellular glucose or glucose-6-phosphate sensors and downstream signaling cascades necessary to achieve Spitzenkörper and polarisome orientation.

There are several caveats to our analysis of initial displacement and branching. The first is that our image processing code and experimental design focused on hyphal growth in this study, rather than symmetry breaking at germination. Inoculating ungerminated conidia directly into the gradient chamber and observing conidial germination immediately after inoculation could begin to answer the question of whether conidia break symmetry towards higher glucose concentrations or whether orientation happens shortly after germination. Additionally, while our image processing code tracked growing hyphae very well, it occasionally artifactually split long hyphae into smaller hyphae, resulting in miscalled new growth initiation or branches.

### Model for fungal nutrient chemotropism

Bacterial chemotaxis is accomplished through a “tumble and run” model of moving through a gradient in which the ratio of time bacteria spend swimming in a straight line or “tumbling” to change direction controls their direction and speed [34]. This ratio is controlled by whether nutrient concentrations are increasing [34]. While it is possible to imagine fungal hyphae follow a related “turn and grow” model, the hyphal growth trajectories we measured are not consistent with the bacterial “tumble and run” model where trajectories alter between long straight runs and periods of turning (Fig 3A and 4A and Movies S3 and S5) [35]. Additionally, our data suggest that while the overall direction of fungal turns is dependent on the direction of the glucose gradient, fungi growing up the glucose gradient turn as much as fungi growing down the glucose gradient or in uniform glucose (Fig S11B).

Instead, we posit fungal chemotropism may be accomplished through a combination of active molecular sensing and emergent properties of growing hyphal networks. *N. crassa* cells initiate growth towards both glucose and 2-deoxyglucose, indicating that chemotropism during and/or shortly after germination is due to molecular sensing of glucose molecules. Cells only exhibited the physiological mechanisms of chemotropism that occur later in cellular growth (i.e., turning, branching, and faster growth) towards glucose. This could either be because these mechanisms are an emergent property of fungal cellular growth or because of the differences in the molecular response to glucose and 2-deoxyglucose. Thus, our data is consistent with a model in which fungal chemotropism is the combination of molecular sensing of glucose that initiates hyphal growth towards higher glucose concentration combined with subtle, random turns that lead to faster growth and, thus, more branches, when hypha orient up the gradient (Fig 8). Our model of fungal chemotropism may help to elucidate mechanisms through which fungal pathogens detect and grow into hosts and direct fungal growth in green biomaterials.

## MATERIALS and METHODS

### N. crassa strains and culturing

All experiments were performed with the *N. crassa* wild type reference strains FGSC 2489 obtained from the Fungal Genetics Stock Center [36]. *N. crassa* cells were grown from freezer stocks on Vogel’s minimal medium [37] + 2% sucrose + 1.5% agar (BD Difco Bacto) slants for 2 d at 28°C in the dark and 4 d at 28°C in constant light. *N. crassa* conidia were harvested from slants with sterile double-distilled H_2_O for inoculation. Experiments were performed using Vogel’s minimal medium [37] with 50 mM NH_4_Cl instead of 25 mM NH_4_NO_3_ (VMM NH_4_Cl) either without a carbon source or with glucose (VWR) and/or 2-deoxyglucose (TCI) added at the indicated concentration.

### Assembling the gradient chamber

The nutrient gradient chambers were constructed using two agarose blocks containing VMM NH_4_Cl with the indicated glucose concentration, liquid VMM NH_4_Cl without a carbon source, and a polydimethylsiloxane (PDMS) cover slip (Specialty Manufacturing, Inc.). To make the agarose blocks, we dissolved low melt ultrapure agarose (Invitrogen 16520-100) into filter sterilized VMM NH_4_Cl with the indicated concentration of glucose (0 mM, 0.17 mM, 0.56 mM, 1.7 mM, 5.6 mM, 17 mM, or 56 mM) and/or 2-deoxyglucose (0 mM or 0.8 mM) to a final low melt agarose concentration of 3% w/v. We then poured 15 mL of the VMM NH_4_Cl 3% agarose solution into a 6 cm petri dish and allowed the plate to solidify for 1 h to create agarose that was 6 mm thick. We cut the solidified VMM NH_4_Cl 3% agarose into 6 mm x 25 mm rectangles to generate 6 mm x 6 mm x 25 mm agarose blocks. To ensure that the blocks had the same liquid content, each block was then soaked in VMM NH_4_Cl with the indicated concentration of glucose and/or 2-deoxyglucose for 3 h prior to assembling the chamber. All blocks to be placed on the right side of the chamber were also soaked in 104 µM Rhodamine B to track formation of the gradient. To make the PDMS coverslip, we used a Cricut cutting machine (Cricut). We used the Cricut Design software to cut 2 mm x 25 mm rectangles from the PDMS sheet (Specialty Manufacturing, Inc.).

We inoculated 10^7^ freshly-harvested conidia in 5 mL liquid VMM NH_4_Cl 1% glucose and incubated at 28°C in constant light with constant shaking at 200 rpm for 3 h. After 3 h, we pelleted the germlings by spinning at 4000 g for 5 min at room temperature. We then washed cells three times in 10 mL of VMM NH_4_Cl without a carbon source. After washing, we resuspended the germlings in 5 mL of VMM NH_4_Cl without a carbon source at 3×10^5^ cells/mL.

To assemble the chamber, we placed two 24 x 50 mm rectangular cover glasses (VWR) on either end of a 50 mm x 75 mm rectangular polystyrene petri dish (VWR) with a 22 mm x 40 mm cover slip in between them. We placed 8 µl of conidial suspension in the middle of each coverslip and covered them evenly with a 2 mm x 25 mm PDMS sheet. We then removed 12 mL of media from the petri dish containing the soaking agarose blocks and removed the blocks from the petri dish using forceps. To remove excess liquid from the agarose blocks, we blotted two sides of the block gently on a Kimwipe (Kimberly Clark) and placed the blocks on the glass slide such that the block contacted the PDMS cover slip. Thus, the hydrogel was in contact with the thin liquid film of the germling suspension. To control for any fluid flow due to convection that might affect the initial alignment of the germlings, we always placed the left block first. Once both blocks were in place, we sealed the rectangular plate closed with parafilm. We began imaging the chambers 1 h after assembly.

### Microscopy

Microscopy was performed using a Nikon Eclipse Ti2-E inverted microscope equipped with a Nikon Plan Fluor 10× DIC L N1 objective (NA 0.30) and a Teledyne Photometrics Kinetix sCMOS camera (16-bit HDR mode, 1 × 1 binning; 2400 × 2400-pixel region, 0.65 µm per pixel), controlled by NIS-Elements (Nikon). We performed three biological replicates (i.e., three separate chambers, each imaged on a different day) for each condition. For each chamber, we used time-lapse microscopy to observe nine 1.56 mm x 1.56 mm fields of view, arranged in a line parallel to the hydrogel blocks (which were 2 mm apart) in the middle of each chamber, taking images every 5 min for 12-15 h. Brightfield images were taken with transmitted LED illumination and 100 ms exposure. We chose a z-position that was slightly out of focus to improve contrast between the hyphae and the background and improve image processing. Three chambers were imaged on each day. To confirm formation of a gradient, we imaged Rhodamine B at every time point by spinning-disk confocal microscopy (Yokogawa CSU-W1) with 561-nm laser excitation (Nikon LUN-F laser unit, 20% power), a Di01-T405/488/568/647 dichroic mirror, a TRITC emission filter, and 200 ms exposure.

### Measuring gradient development using dye

To measure the dye profile over time (Fig 1B), Rhodamine B fluorescence (561-nm channel) was recorded together with every brightfield image (every 5 min) in all nine fields of view of each of three 0 mM → 1.7 mM glucose chambers (27 fields of view; 104 µM Rhodamine B in the right block). For each raw fluorescence image (2400 × 2400 pixels, 0.65 µm per pixel), the intensity was averaged along the image height to give a profile along the direction of the gradient (1560 µm), and these profiles were averaged over the 27 fields of view for each time point, using the first 145 time points, which all fields of view share. The first line in Fig 1B is the first image (t = 0, start of imaging); each further line is the mean of 12 consecutive images (1 h: images 2–13, 14–25, …, 134–145), plotted at the time at the center of that hour (32.5, 92.5, …, 692.5 min). All 13 lines were normalized together as (I − I_min)/(I_max − I_min), where I_min and I_max are the lowest and highest intensity values over all lines (108 and 6118 camera counts). No flat-field or background correction was applied. Imaging started approximately 1 h after the chambers were assembled.

### Image analysis

Raw images were processed in two stages, both implemented in MATLAB (R2023b, MathWorks). First, growth that occurred in each recent time window was isolated by subtracting registered images taken a fixed interval apart. Second, using code we wrote with assistance from Claude, Opus 5.5, (code available: 10.5281/zenodo.25640396) the resulting growth maps were cleaned, and the tip of every growing hypha was followed from frame to frame, giving one trajectory per hypha together with its branching events. The trajectory images and movies were rendered in Python 3.10 (NumPy, SciPy, pandas, Matplotlib, Pillow and h5py; movies encoded with FFmpeg 4.4). Extracted hyphal trajectories were then analyzed in Python 3.12.2 (packages pandas 2.2.3, numpy 1.26.3, matplotlib 3.10.8, seaborn 0.13.2, scipy 1.16.3, and statsmodels 0.14.6) to characterize those trajectories and perform statistical tests between conditions.

### (i) Pre-processing: isolating new growth by image subtraction

Because the imaging chamber was approximately the height of a single *N. crassa* hypha, hyphae were reasonably stationary from one frame to the next. Hyphae were also darker than the background of each image. Therefore, new growth could be isolated by subtracting dark regions present in the previous frame from the current frame.

We first had to normalize the brightness of all images across each movie and correct for slight changes in the stage positioning. To normalize image brightness, we rescaled the brightness of all images in a time course using the minimum (set to 0) and maximum (set to 1) intensity present in the entire movie, so that differences in dark regions present in the frames were comparable throughout the entire movie. To correct for small movements of the microscope stage, the earlier image of each pair was aligned to the current image before subtraction. To find the shift between the two images, we compared the central 512 × 512-pixel region (333 µm × 333 µm) of both images at every possible relative shift and chose the shift at which the two regions were most similar, i.e., the maximum of their normalized cross-correlation (MATLAB normxcorr2). Before this comparison, the contrast of both regions was increased by stretching their intensities over the full range, with the darkest and brightest 1% of pixels saturated (MATLAB imadjust). The earlier image was then shifted by this offset, a whole number of pixels.

Using these normalized movies, we then isolated new growth. For each frame at time *t*, we subtracted the intensity of the frame from 50 min (Δ*t*) earlier (i.e., 10 frames earlier) to allow for the growing tip to advance beyond the noise in our images but still be short enough to track successive growth, using the equation:

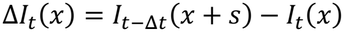

Where *I* is image intensity, *x* is position, and *s* is the stage movement translation between the two frames. Because hyphae are usually dark, hyphal material that appeared during the window gives a positive Δ*I*. Thus, only hyphae absent from the frame from 50 min earlier are retained.

We then rescaled the differences between each image to a range of 0 to 1 and segmented with a locally adaptive threshold (MATLAB *imbinarize*, adaptive method, sensitivity 0.5) to cope with uneven illumination across the field of view. Groups of touching pixels (pixels sharing a side, not only a corner, i.e., regions with 4-connectivity) that covered 100 pixels (42 µm²) or less were discarded as presumed noise or debris present on the slide or in the conidial preparation.

To determine growth continuity, a second difference image was computed from images at Δ*t* = 25 min and Δ*t* = 75 min. We assumed a growth region in this earlier window that overlapped by 25%-75% with a growth region in the current growth image was growth front that extended through both growth windows, and, thus, continuing growth. A region with ≥75% overlap was defined as a stationary object. We defined regions that overlapped by less than 25% as unrelated growth (i.e., growth not from the same hypha).

We used this information to create a pre-processed image with growth that occurred in the last 50 min saved in the blue channel, continuing growth saved in the red channel, and the normalized raw image saved in the green channel. Because each pre-processed image requires 15 preceding frames, our first pre-processed image and the start of hyphal tracking for each movie is from frame 17 (i.e., 80 min).

### (ii) Hyphal tip tracking

Our goal was to track each growing hyphal tip with a single trajectory from where it starts as a spore, as a germling, as a branch point, or at the image border until it stops growing or grows out of the field of view. We implemented this with a custom MATLAB pipeline (code written with assistance from Claude, Opus 5.5) (code available: <u>10.5281/zenodo.25640396</u>) that took the pre-processed images as input and used the raw images for validation.

We first cleaned the image by removing all changes between images that were not hyphal growth, typically due to optical shadows, debris, optical halos around the hyphae, and intracellular movement (i.e., cytoplasmic flow, etc.). To do this, we first had to compute a hyphal mask from the raw image. We flat-field corrected the raw image by dividing by a background estimate (a gray-scale closing at one-quarter resolution to remove the hyphae followed by Gaussian smoothing). A pixel was classified as being in a hypha if it was darker than the local background by at least three times the local noise. Some hyphae were wide and pale with dark edges, so we also classified pixels as hyphae if they lay on an intensity edge at least three times stronger than the noise. We then compared each frame with this hyphal mask.

Each connected growth signal was then kept or removed in its entirety based on the following criteria. (1) To remove shadows and debris, at least 30% of the growth signal had to lie within 6 pixels (3.9 µm) of a hypha in the current frame. (2) As an additional step to remove shadows and debris, we removed growth signal that was smaller than 40 pixels (17 µm²), wider than 20 pixels (13 µm; mean width = 2 × area/perimeter), nearly round (squared major axis/area < 1.6), or lying along the image border (within 40 pixels of the border and elongated along it). (3) To remove any intracellular movement, we removed all growth signals where at least 70% of the pixels overlapped with a hypha present 10 frames (50 min) earlier. We allowed exceptions for growth signals that had at least 60 connected pixels that did not overlap with the old hypha, which we assumed were new growing tips.

To detect tips and link tip growth from frame to frame in a single hypha, we split the cleaned image into connected regions and assigned each region to an actively growing tip. The assignment weighed the distance from the new growth to the tip’s predicted position (extrapolated from its recent velocity vector) with penalties for growth behind the tip or along another hypha. Growth up to 30 pixels (20 µm) ahead of the trajectory of an active tip was reserved for that tip, so that a tip crossing another hypha was assigned to the correct hypha. After each growth step, the centroid of the new-growth region lying farthest ahead along the growth direction was recorded as the tip position.

Some hyphae were split into several tracks due to intermittent growth signals. We merged these tracks into a single hypha in a post-processing step when at least one of the following conditions was met: (1) a new track emerged at the tip of a hypha that stopped growing at the same time (within 2 frames) and continued within 30° of its direction, (2) a new track started ≤30 frames after an old track stopped, within 40 pixels (26 µm) of where the old tip would have been by then, and within 120 pixels (78 µm) of its last position, heading within 60° of the old direction and at a similar growth speed (within a factor of 3), (3) a new track started within 20 pixels (13 µm) of the end of a stopped track and grew outward from it (within 35°), and/or (4) a new track started on an existing hypha and was connected along it to the tip of a track (a tip ≤60 pixels away that had grown within the previous 30 frames and was heading towards it, or a tip reached by following the hypha back ≤40 pixels); if it was instead connected to the body of the hypha, it was classified as a branch.

We defined four major classes of track origin. (1) Tracks that were present in the first tracked frame (i.e., conidial germination or growth of germlings present in the initial inoculum). (2) A branch was defined as a new track that emerged from the body of an existing tracked hypha. (3) New growth that had no connection to any tracked hyphae (i.e., a spore that germinated after the start of the movie). (4) Hyphae that entered from the edge of the field of view, which was defined as a hypha whose initial growth was tracked within 5 pixels of the image border. We also noted tracks that grew out of the field of view, which were defined as tracks whose last recorded growth was within 5 pixels of the image border.

For every branch, we recorded the branch point on the parent hypha, the angle between the parent hypha’s local growth direction and the branch’s initial direction, and the distance a branch tip grew from the parent hyphal body. Branches were counted only if the tip grew at least 20 µm away from the parent hyphal body. We then defined the start of this new branch track at the branch point on the parent hypha. If new growth started within 25 µm of the origin of a parent that started growth from a spore (i.e., a parent present at the start of tracking or that germinated after we began tracking), we defined that growth as an additional germ tube, rather than a branch event. To distinguish branching events from situations when one hypha crosses another hypha, we classified apparent branches that emerged where other hyphae met, and where another tip had passed within the preceding 8 frames, as crossings. If the new growth continued the direction of the incoming tip (within 60°), we merged it into that tip’s track; otherwise, it was kept as a separate track labeled as a crossing. Crossings were not counted as branches.

Once tracks were defined, we smoothed the tracks by removing back-and-forth movement. We defined this as a reversal of more than 120° over a step shorter than 60 pixels (39 µm). We also discarded all tracks presumed to be debris, which we defined as tracks whose footprint stayed within 20 µm, compact blobs shorter than 50 µm, tracks with ≥60% of their footprint within 40 pixels of one image border and running along it, or tracks shorter than 60 µm that never showed continuing growth.

In total, 49,188 tracks were obtained from the 270 fields of view, of which 2,787 (5.7%) entered from outside the field of view. Across all conditions, 7,728 branches, 5,336 additional germ tubes and 1,543 crossings were identified.

### (iii) Sources of artifacts and validation

Hyphal growth was not perfectly smooth, and the density of cells in the chamber led to a significant number of hyphal crossings. On average, 45-77% of the growth signal in each chamber survived the cleaning step. Because some growth signals were lost or intermittent, long hyphae were sometimes split into several tracks. Therefore, the total number of tracks is larger than the actual number of hyphae. We reduced the influence of these fragments by primarily tracking tip growth, rather than full hyphae.

Track lengths underestimate the true length of some hyphae: hyphae that grew out of the field of view were tracked only until they left it, hyphae that grew in from outside the field of view (5.8% of tracks) had an unknown origin, and growth during the first 80 min of imaging was not tracked because the first pre-processed image is frame 17 (80 min). Such hyphae are therefore under-represented in analyses restricted to long hyphae.

When hyphae cross, the two track identities were typically preserved. However, a tip could occasionally be assigned to the wrong hypha or be recorded as a branching event when two hyphae crossed. Additionally, secondary germ tubes and branches were distinguished only by their distance from the origin of a hypha that grew from a spore, with germ tubes defined as new hyphae emerging less than 25 µm from the spore and branches defined as new hyphae emerging greater than 25 µm from the spore. Thus, branch counts, branching angles, and germination events are estimates.

To classify the kinds of artifacts present in our analysis, every tracked movie was checked by human eye. We correlated the brightfield image to a movie with each tracked hypha in its own color. We classified artifact types and quantified their frequency by carefully observing 11,507 tracks by human eye (Fig S2).

### Measuring tip velocity

The MATLAB image processing scripts output a table of inferred hyphal growth tracks characterizing the pixels assigned to each hypha’s new growth from frame to frame. The tip velocity vector at each frame was calculated by subtracting the location of the tip centroid in the current frame from the tip centroid in the following frame. Total displacement for each hypha was calculated as the first tracked centroid subtracted from the last tracked centroid. Initial displacement and final displacement were calculated from the first and last five frames of tracked motion, respectively.

These velocity and displacement vectors were then characterized as up, down, left or right by the magnitude and direction of the largest component of the velocity vector, x vs y.

Angle relative to the gradient was defined as 90° equal to motion directly towards the higher sugar concentration and –90° equal to motion directly away from the higher sugar concentration. This angle was calculated as the inverse sine of the x-component of velocity or displacement divided by the magnitude of the total velocity or displacement. The turning angle of a given hyphae was then calculated as the angle of displacement over the last five frames of hyphal growth minus the angle of the first five frames of hyphal growth, and the turning angle of any given tip measurement during the entire length of the hypha’s growth was the angle of its velocity in a given frame minus the angle of the hyphae’s displacement in the first five frames of growth.

### Statistical significance tests

All experiments were performed with three biological replicates. Each biological replicate had nine fields of view, which were treated as technical replicates. Tip or hyphal data from each technical replicate was averaged across the technical replicates to get a single value for each biological replicate. At least 20 hyphae were tracked in each field of view. Statistical significance was determined using either a two-way ANOVA or a two-tailed two-sample *t*-test with multiple hypothesis correction by the Benjamini-Hochberg procedure, as appropriate for the data being analyzed, and is indicated in the respective figure legend. All statistical tests and the resulting p-values and adjusted p-values are available in Dataset S1.

### Data and code availability

The MATLAB code to track fungal hyphae is available at Zenodo (<u>10.5281/zenodo.25640396</u>). The hyphal and tip growth tracking data (Datasets S2 and S3, respectively) and supplemental movies are available at Zenodo (<u>10.5281/zenodo.25641027</u>). The data underlying each summary graph is available in Dataset S1.

## ACKNOWLEDGEMENTS

This work was supported by a Schwartz Research Fund Visionary Grant to L.B.H. This study is based on work supported by the National Science Foundation Graduate Research Fellowship to R.E.S. under grant number DGE-2139899. N.X. acknowledges support from Nanyang Technological University through the Start-Up Grant (SUG, grant no. #026382-00001).

## FIGURES

**Fig S1.**
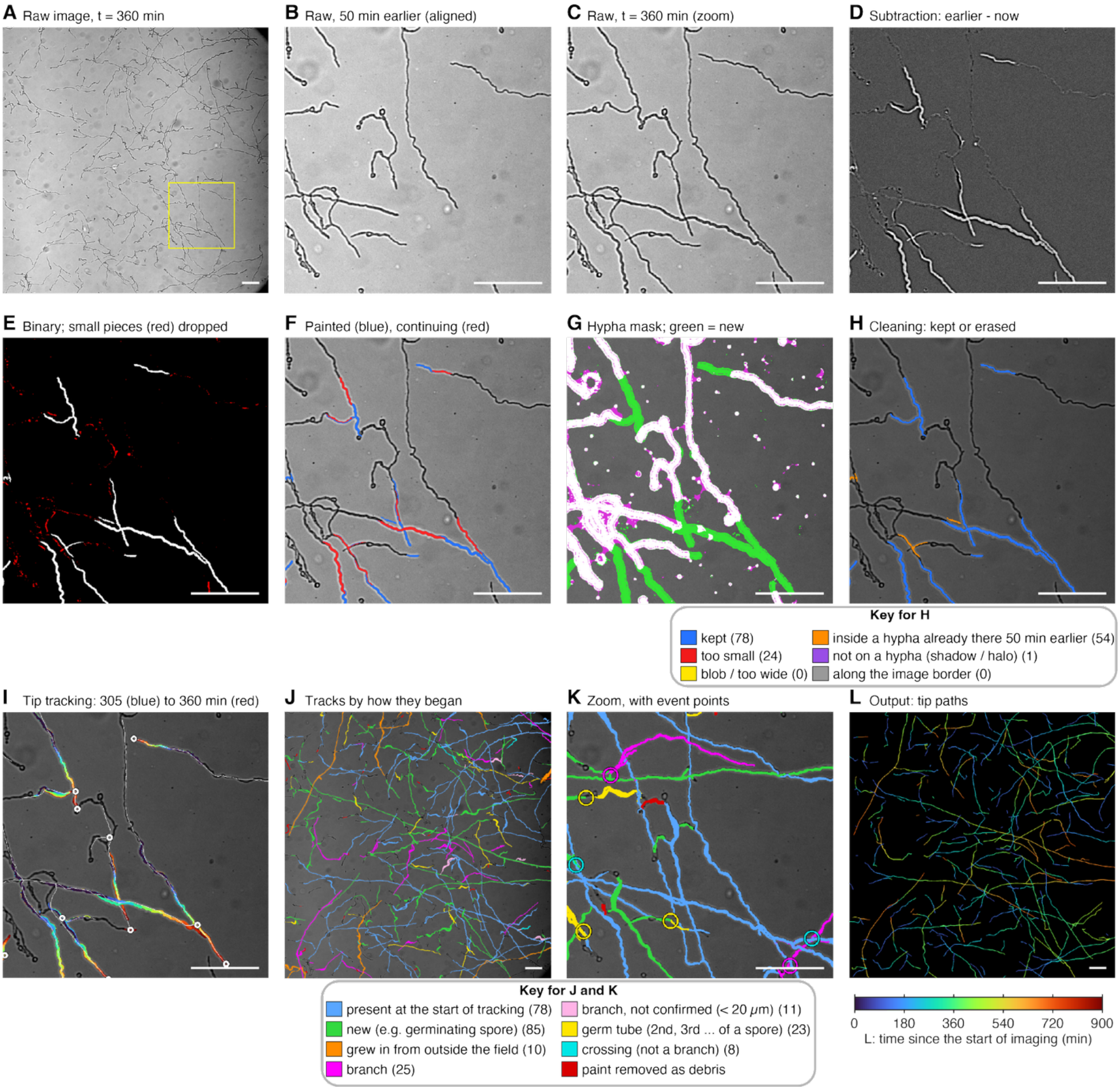
Image processing and hyphal tip tracking of an example 0 mM to 1.7 mM glucose chamber field of view at t = 360 min after the start of imaging. **(A)** Raw bright-field image. The yellow box marks the region shown in **B–I** and **K**. **(B, C)** The indicated region **(B)** 50 min (10 frames) earlier, aligned to C by cross-correlation, and **(C)** at t = 360 min. **(D)** Subtraction of **C** from **B**. Hyphae are dark in bright field, so hyphae that grew during the last 50 min appear bright. **(E)** Adaptive threshold of **D**. Connected pieces of 100 pixels or fewer (red) are discarded; the rest (white) is the growth painted in this frame. **(F)** Painted growth (blue) on the raw image. Painted growth that was also painted in the subtraction made 25 min earlier is marked as continuing growth (red); it is used later to confirm that a track is a growing hypha. **(G)** Hyphae mask of the raw image: pixels darker than the local, flat-field-corrected background, or on a strong edge. Green, hyphae present now but not 50 min earlier; white, hyphae present at both times. **(H)** Each painted piece is kept (blue) or erased. Pieces are erased if they lie inside a hypha that was already present 50 min earlier (for example, cytoplasm moving inside a hypha or a hypha shifting), are not part of a hypha (shadows and halos), are smaller than 40 pixels, are blob-shaped or wider than 20 pixels, or lie along the image border. Numbers in brackets give the pieces of each kind in this frame over the whole field. **(I)** The kept growth of successive frames (time of growth labeled by color, 305 min in blue to 360 min in red) is assigned to growing tips. White lines are the tip paths, and dots are the current tip positions. **(J)** Footprints of all tracks in this field of view over the whole movie colored by how each track began: present at the start of tracking (80 min after the start of the movie), a new hypha that appears after the start of tracking (i.e., from a germinating spore), entering from outside the field of view, or growing out of an existing hypha. A track that grows out of an existing hypha is a branch (confirmed when the new tip grows at least 20 µm away from its parent hypha), an additional germ tube from the original conidium (starting within 25 µm of where a hypha from a spore started), or a crossing of two hyphae (growth that emerges where two hyphae meet; not counted as a branch). Red indicates growth removed as debris, which includes tracks that never showed continuing growth and stayed shorter than 60 µm, tracks that stayed within 20 µm of the “parent” hypha, compact blobs shorter than 50 µm, and tracks running along the image border. Numbers in brackets in the legend indicate the number of tracks of each type in this field. **(K)** Zoom of **J** with circles at the base of each branch (magenta), germ tube (yellow), or crossing (cyan). **(L)** The resulting tip path of every track, colored by the time of growth (as in Fig 1E). Scale bars are 100 µm.

**Fig S2.**
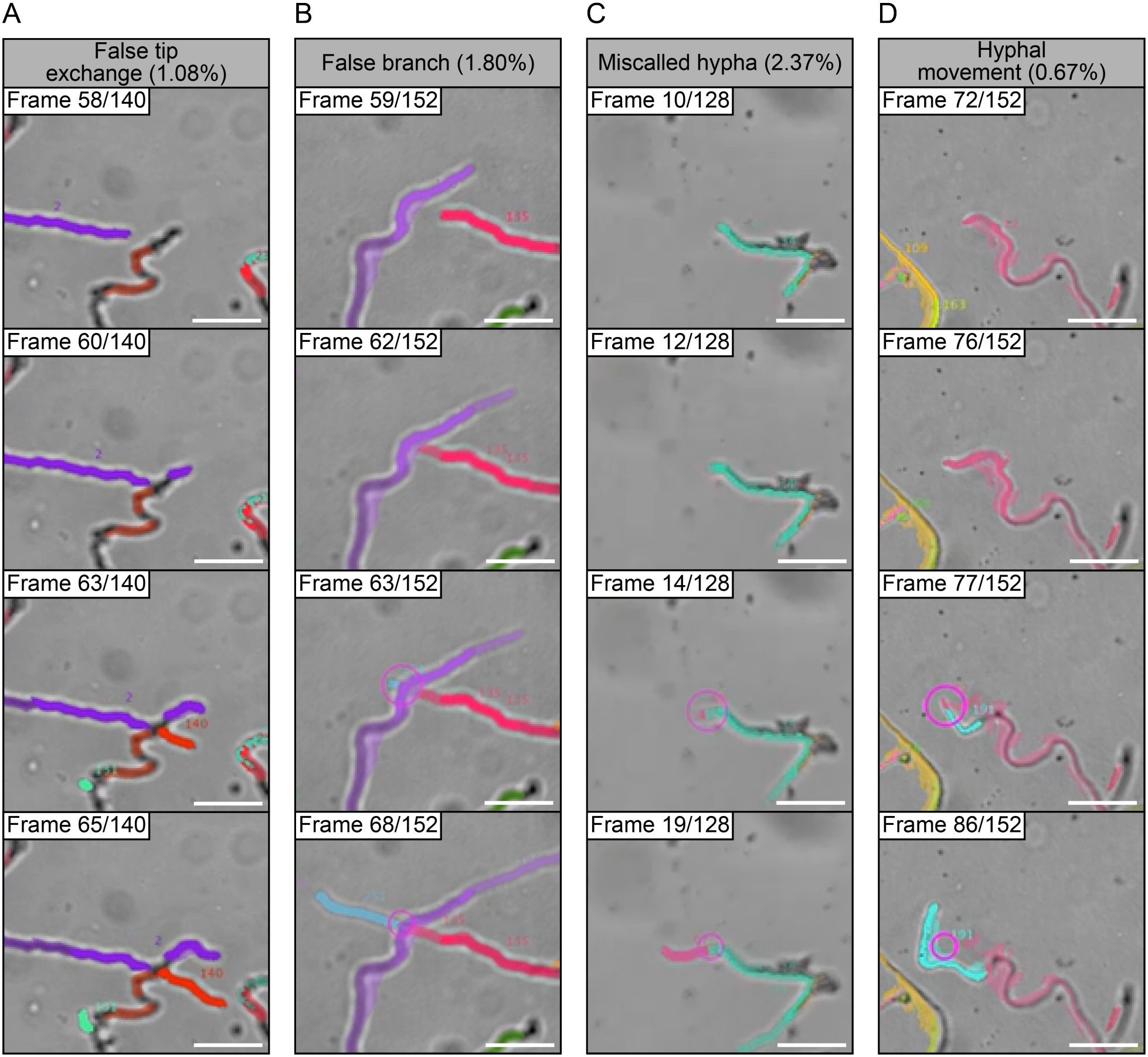
Artifact types. We counted artifacts across 11,507 tracks from a representative set of images. **(A)** False tip exchange: crossing hyphae whose tips are exchanged after the cross causing a false turn in both hyphae (124 tracks out of an observed 11,507 tracks: 1.08%). Shown is a representative example time course of false tip exchange from the 0 mM to 56 mM glucose chamber. **(B)** False branch: Crossing hyphae that are miscalled as a new hypha or a branch (207 tracks out of an observed 11,507 tracks: 1.8%). Shown is a representative example time course of a false branch from the 0 mM to 56 mM glucose chamber. **(C)** Miscalled hyphae: A single growing hypha whose growing track was miscalled as a new hyphae or branch (273 tracks out of an observed 11,507 tracks: 2.37%). Shown is a representative example time course of a miscalled hypha from the 1.7 mM to 2.5 mM glucose chamber. **(D)** Hyphal movement: Abrupt hyphal movement (likely caused when a hypha is not sandwiched tightly enough between the glass and PDMS coverslips) miscalled as a new hypha or a branch (77 tracks out of an observed 11,507 tracks: 0.67%). Shown is a representative example time course of a false branch from the 0 mM to 17 mM glucose chamber. Scale bar is 50 µm.

**Fig S3.**
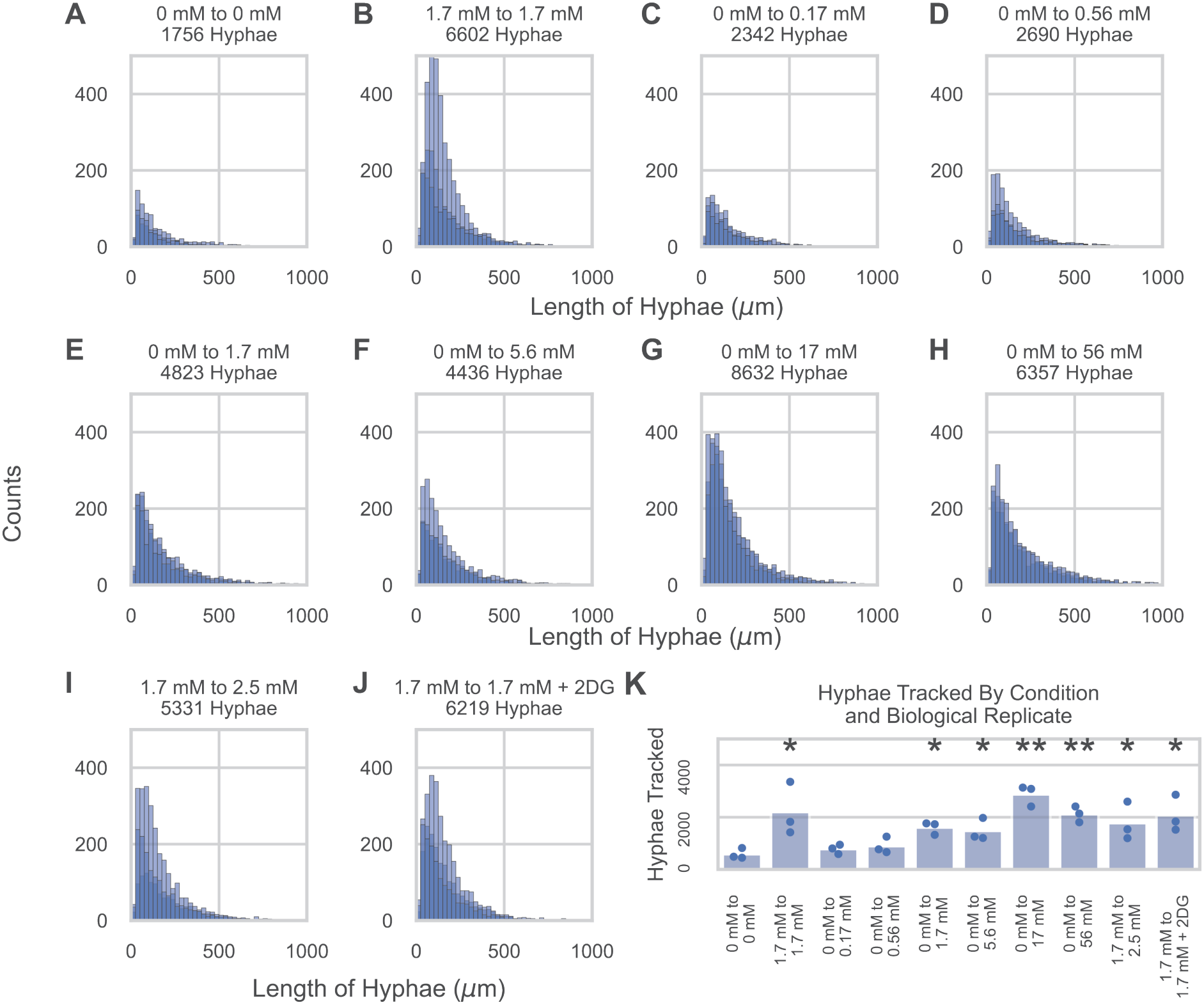
Distribution of hyphal length and number of hyphae in each condition. (A-J) The length of all hyphae tracked in the indicated chambers separated by biological replicate shown in different shades of blue. **(K)** The total number of hyphae tracked in the indicated chambers. Bars are the averages and dots are the individual data points of three biological replicates. Chambers are described with the concentration of glucose and/or whether there is 0.8 mM 2-deoxyglucose (2DG) in the left block first and right block second (i.e., 0 mM to 1.7 mM indicates 0 mM glucose in the left block and 1.7 mM glucose in the right block). The data underlying graphs in this figure can be found in Dataset S1 and <u>10.5281/zenodo.25641027</u>.

**Fig S4.**
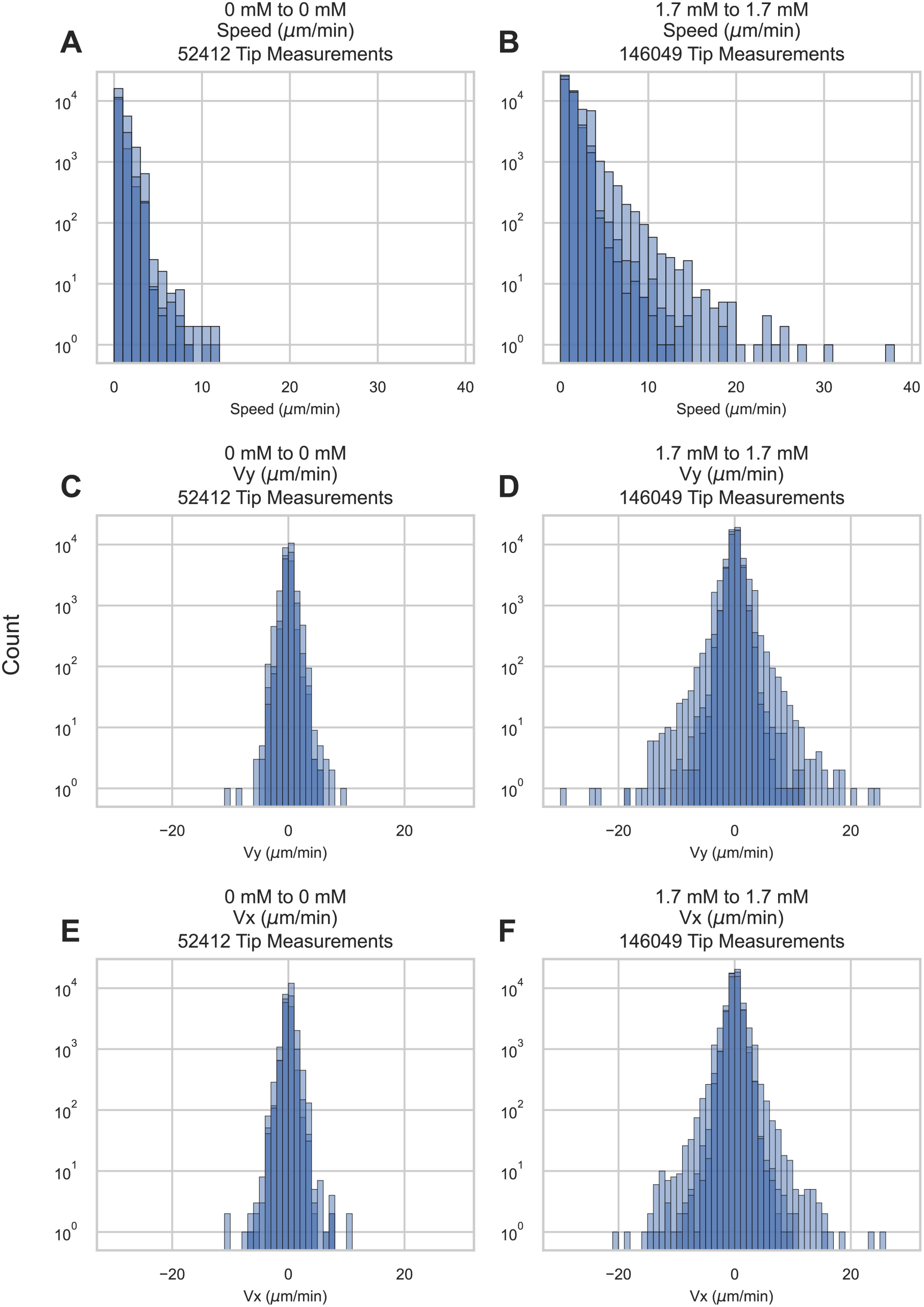
Distribution of tip speed, V_y_, and V_x_ for measurements of tip velocity in the 0 mM to 0 mM glucose and 1.7 mM to 1.7 mM glucose chambers. (A-B) Distribution of tip speeds in the **(A)** 0 mM to 0 mM and **(B)** 1.7 mM to 1.7 mM glucose chambers separated by biological replicate shown in different shades of blue. **(C-D)** Distribution of tip V_y_ in the **(C)** 0 mM to 0 mM and **(B)** 1.7 mM to 1.7 mM glucose chambers separated by biological replicate shown in different shades of blue. **(E-F)** Distribution of tip V_x_ in the **(E)** 0 mM to 0 mM and **(F)** 1.7 mM to 1.7 mM glucose chambers separated by biological replicate shown in different shades of blue. The data underlying graphs in this figure can be found in <u>10.5281/zenodo.25641027</u>.

**Fig S5.**
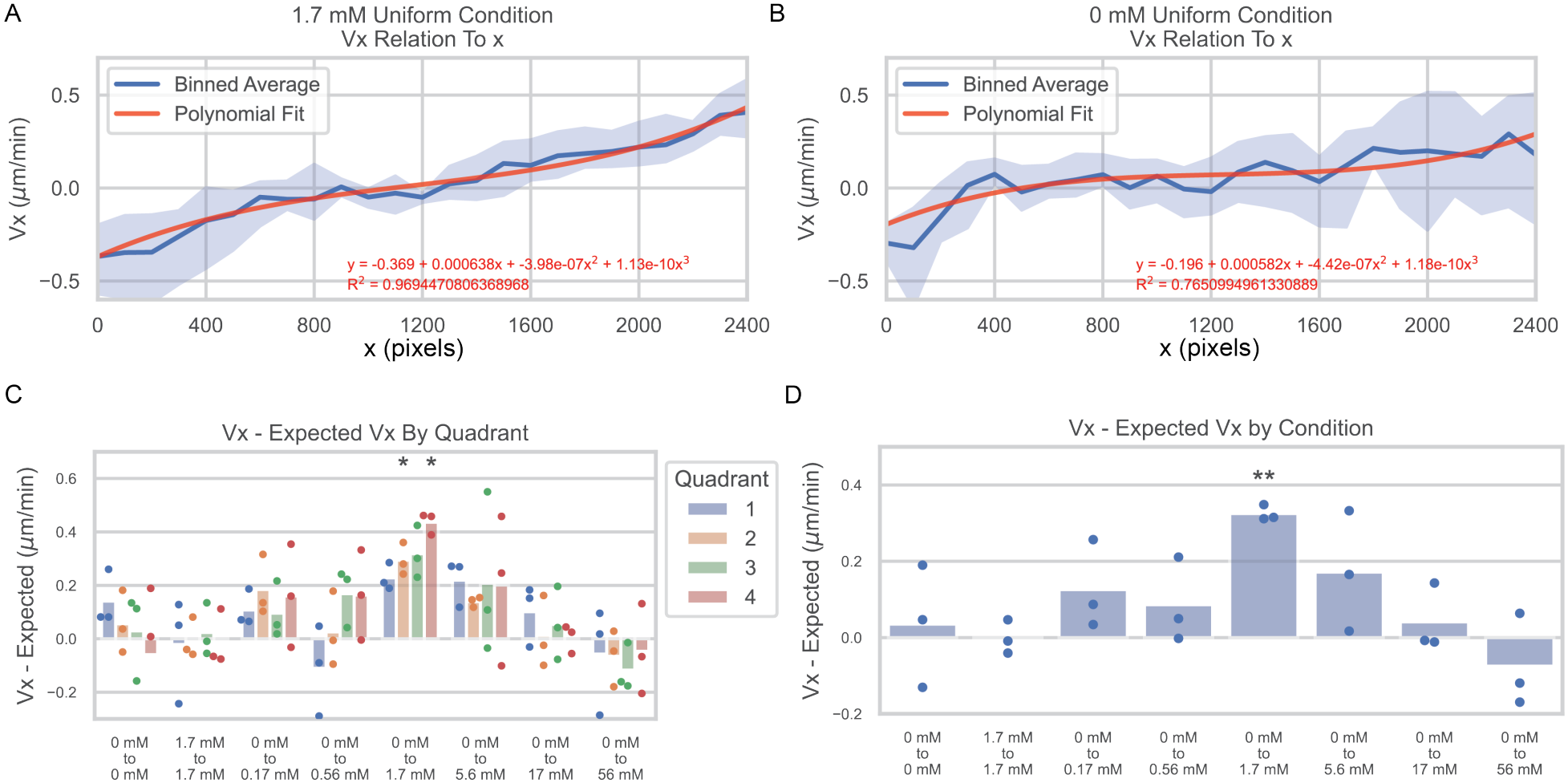
Hyphal growth is biased towards the agarose blocks in the absence of a glucose gradient. (A-B) V_x_ relative to location in the **(A)** 1.7 mM to 1.7 mM glucose chamber or **(B)** 0 mM to 0 mM glucose chamber. Third order polynomial best fit lines are shown in red and the equations and R^2^ values are indicated on the graphs. Blue line indicates the average of the V_x_ binned to the nearest 100 pixels. The colored band indicates 90% confidence interval of three biological replicates. **(C-D)** V_x_ of the indicated conditions with the expected V_x_ based on x location from the polynomial best fit line subtracted shown **(C)** by quadrant or **(D)** over the entire chamber. Chambers are described with the concentration of glucose in the left block first and right block second (i.e., 0 mM to 1.7 mM indicates 0 mM glucose in the left block and 1.7 mM glucose in the right block). The data underlying graphs in this figure can be found in Dataset S1.

**Fig S6.**
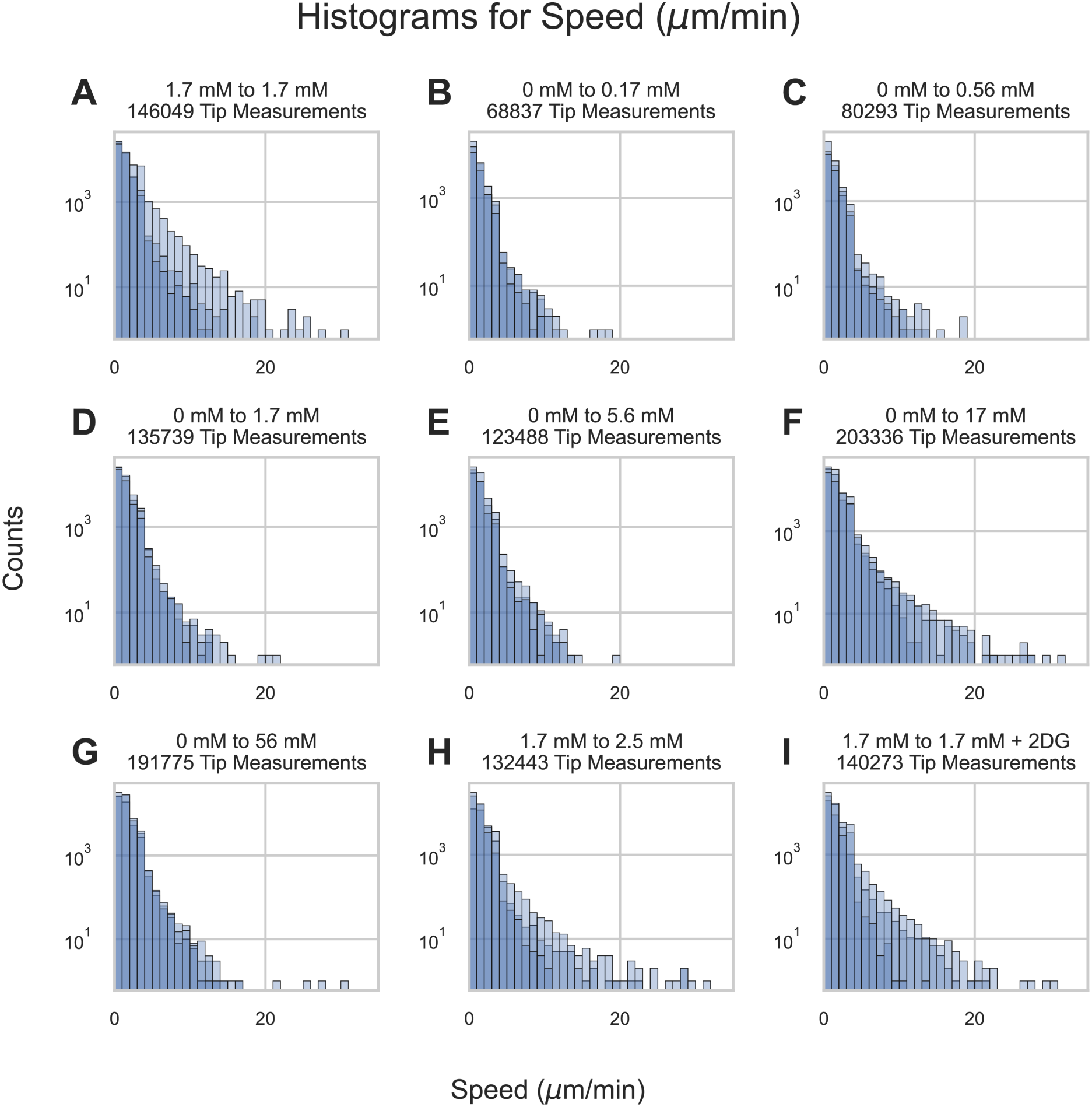
Distribution of tip speed in the gradient chambers. Distribution of tip speed in the indicated chambers separated by biological replicate shown in different shades of blue. Chambers are described with the concentration of glucose and/or whether there is 0.8 mM 2-deoxyglucose (2DG) in the left block first and right block second (i.e., 0 mM to 1.7 mM indicates 0 mM glucose in the left block and 1.7 mM glucose in the right block). The data underlying graphs in this figure can be found in <u>10.5281/zenodo.25641027</u>.

**Fig S7.**
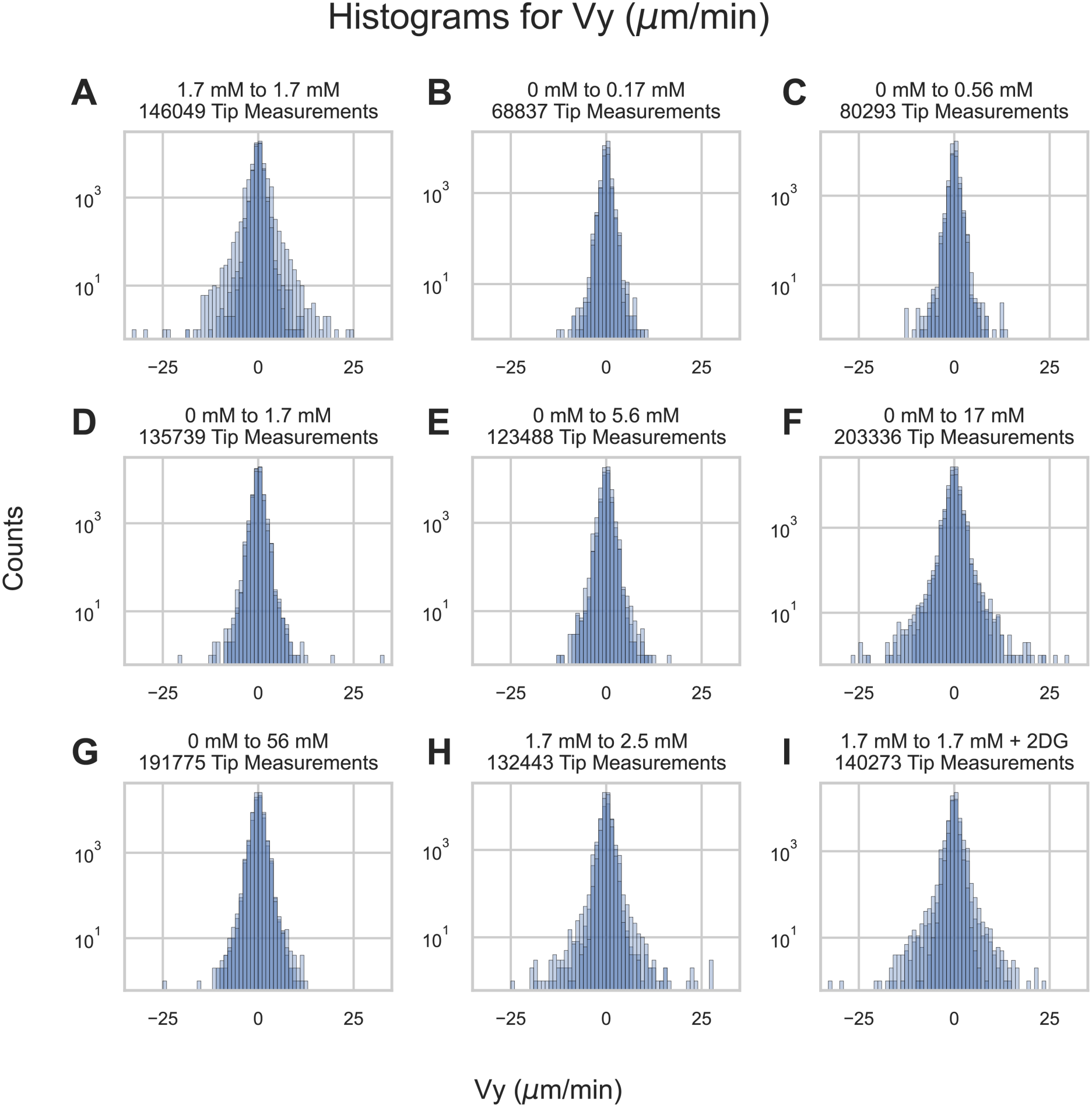
Distribution of tip V_y_ in the gradient chambers. Distribution of tip V_y_ in the indicated chambers separated by biological replicate shown in different shades of blue. Chambers are described with the concentration of glucose and/or whether there is 0.8 mM 2-deoxyglucose (2DG) in the left block first and right block second (i.e., 0 mM to 1.7 mM indicates 0 mM glucose in the left block and 1.7 mM glucose in the right block). The data underlying graphs in this figure can be found in <u>10.5281/zenodo.25641027</u>.

**Fig S8.**
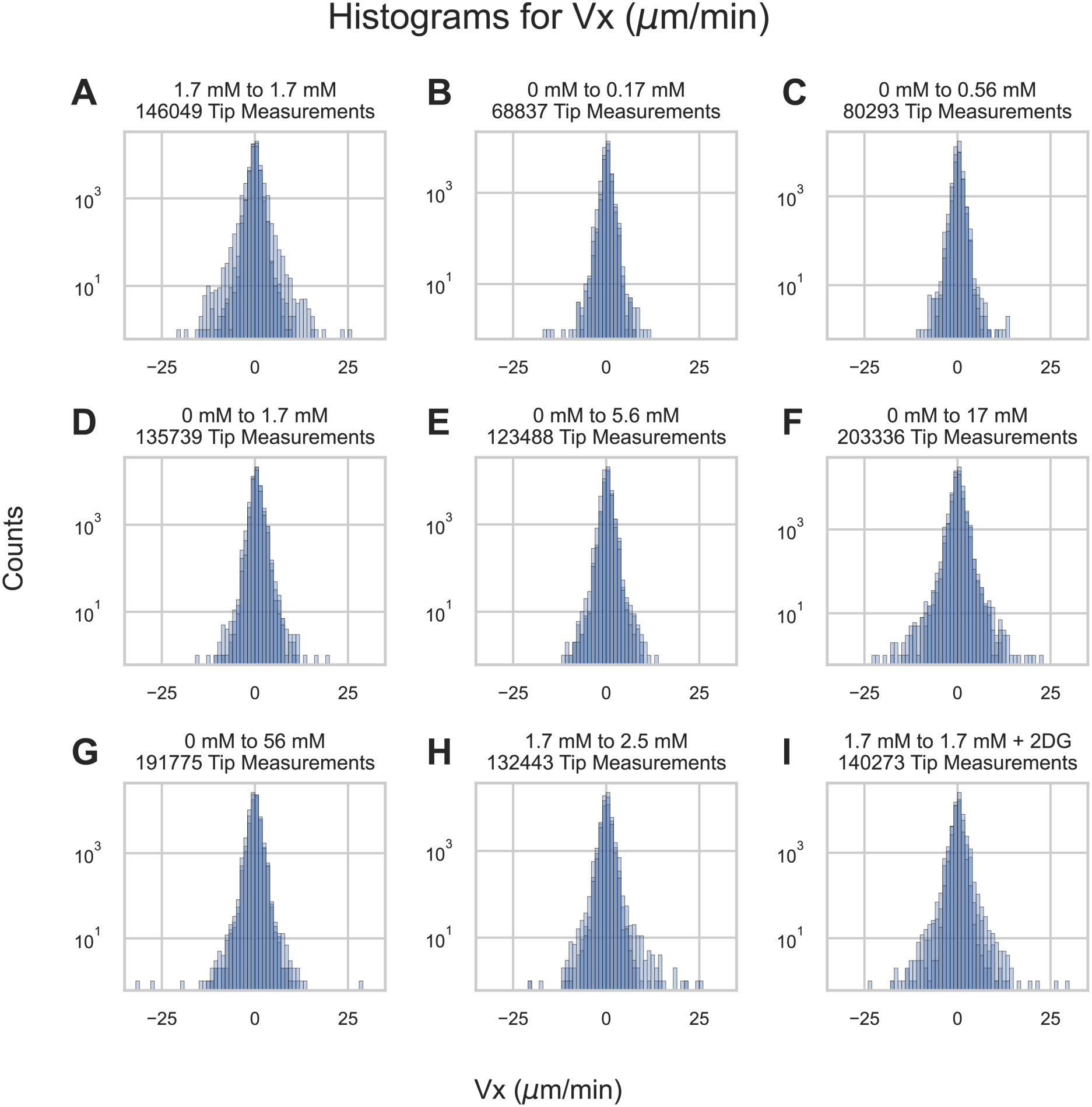
Distribution of tip V_x_ in the gradient chambers. Distribution of tip V_x_ in the indicated conditions with the three biological replicates shown in different shades of blue. Chambers are described with the concentration of glucose and/or whether there is 0.8 mM 2-deoxyglucose (2DG) in the left block first and right block second (i.e., 0 mM to 1.7 mM indicates 0 mM glucose in the left block and 1.7 mM glucose in the right block). The data underlying graphs in this figure can be found in <u>10.5281/zenodo.25641027</u>.

**Fig S9.**
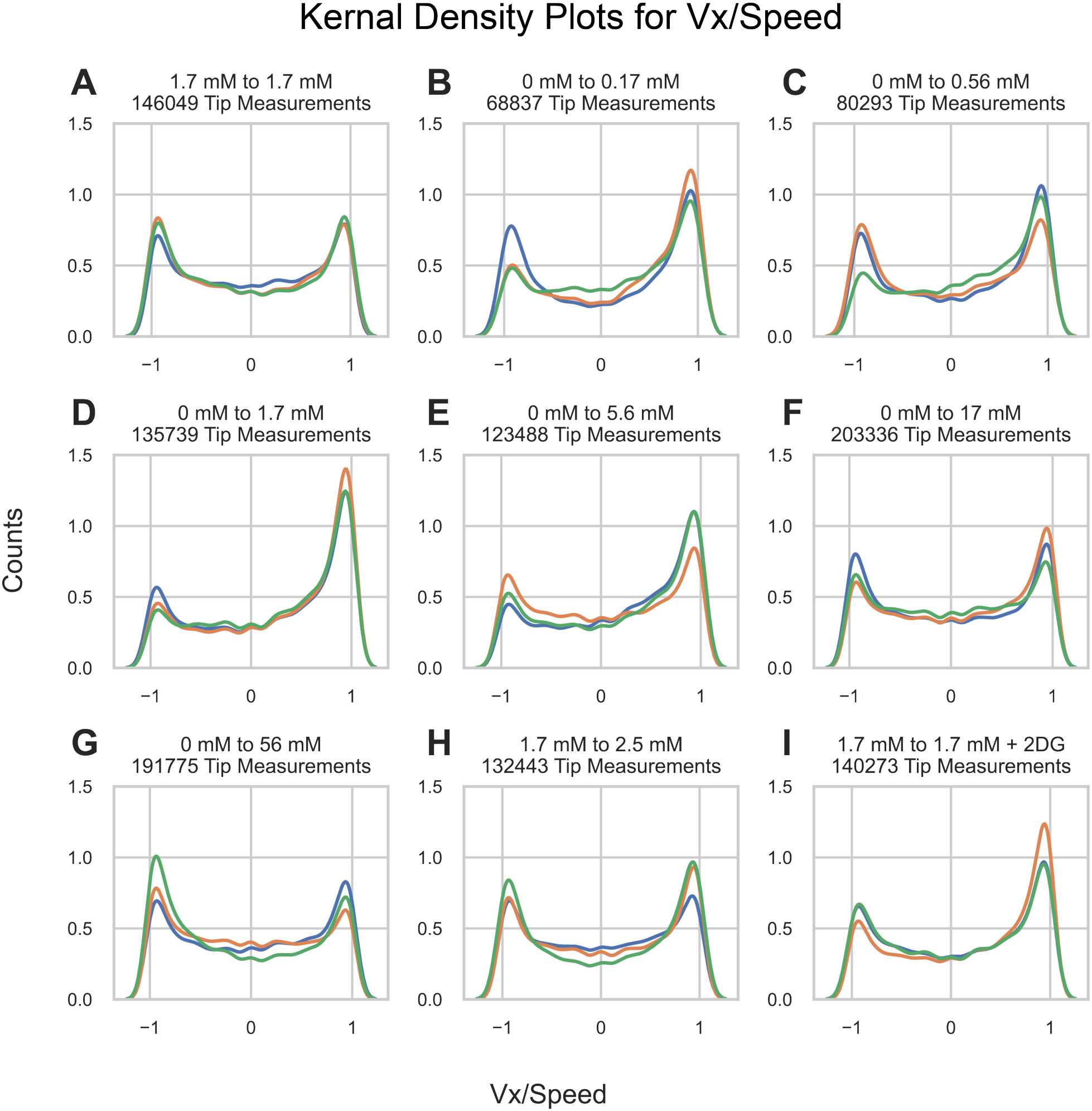
Kernal density plots of V_x_/speed. Kernel density plots of V_x_/speed in the indicated conditions, where positive values are growing towards the right and negative values are growing towards the left. Green, orange, and blue lines show the three biological replicates. Chambers are described with the concentration of glucose and/or whether 0.8 mM 2-deoxyglucose (2DG) is present in the left block first and right block second (i.e., 0 mM to 1.7 mM indicates 0 mM glucose in the left block and 1.7 mM glucose in the right block). The data underlying graphs in this figure can be found in <u>10.5281/zenodo.25641027</u>.

**Fig S10.**
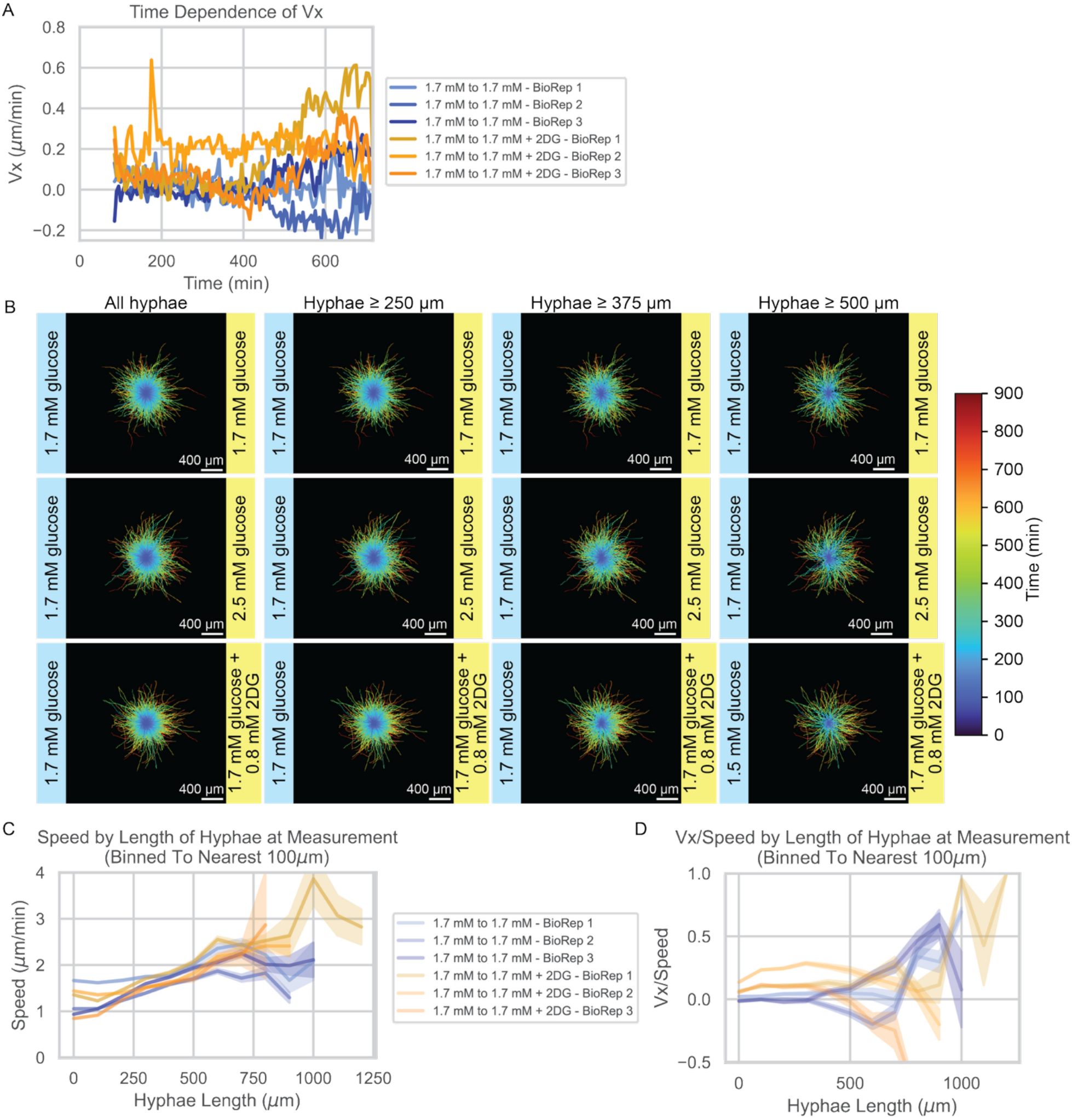
Longer hyphae are not better at finding 2-deoxyglucose than shorter hyphae. **(A)** V_x_ for all hyphal tip velocity measurements in the entire the indicated chamber at the indicated time. Each line is the data from a single biological replicate. **(B)** Tracks of all hyphae or of hyphae that reach at least the indicated lengths in all replicates of the 1.7 mM to 1.7 mM glucose, 1.7 mM to 2.5 mM glucose, or 1.7 mM glucose to 1.7 mM glucose + 0.8 mM 2-deoxyglucose chambers started from a single origin in the center of the image. Scale bar is 400 µm. Color bar indicates the time the growth occurred. **(C-D) (C)** Speed or **(D)** V_x_ divided by the speed of all hyphal tip velocity measurements in the entire chamber as a function of the length of the hypha binned to the nearest 100 µm at the time the tip velocity measurement was taken. Lines are the averages of tip measurements for each of three biological replicates. Colored bands are standard error of the mean for the tip measurements in each biological replicate. The data underlying graphs in this figure can be found in Dataset S1.

**Fig S11.**
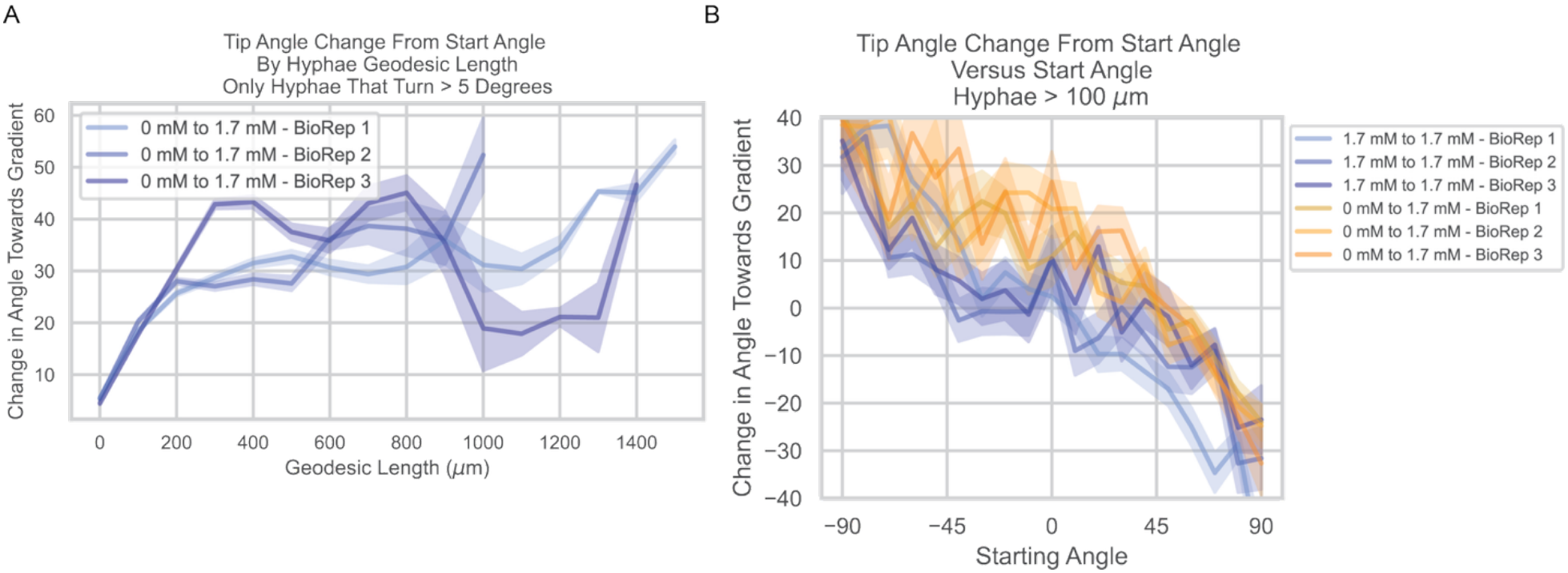
Hyphal tip angle primarily alters due to random movement when hyphae are growing at trajectories close to parallel or antiparallel to the glucose gradient but has a bias towards highest glucose concentration where hyphae are close to perpendicular to the glucose gradient. **(A)** The change in tip angle from the starting trajectory of the hypha compared to the geodesic length of the hypha for hyphae making a turn of at least 5 degrees towards the glucose gradient at the point the tip angle measurement occurred of the three biological replicates in the 0 mM to 1.7 mM glucose chamber. **(B)** The change in the tip angle from the starting trajectory of the hypha compared to the starting trajectory of the hypha in the uniform 1.7 mM glucose chambers and the 0 mM to 1.7 mM glucose chambers. Lines are the average and bands are the standard error of the mean of all tip angles for each biological replicate.

## SI MOVIES

**Movie S1. Dye diffusing across the 0 mM to 1.7 mM glucose chamber.** To confirm the formation of a gradient in the chamber, we used Rhodamine B dye. We placed 104 µM Rhodamine B in one block and 0 µM Rhodamine B in the other block and measured dye intensity across the chamber over time. Black is lowest dye intensity. Yellow is highest dye intensity. Color bar is in Fig 1G. Scale bar is 100 µm. (Available: <u>10.5281/zenodo.25641027</u>)

**Movie S2. Representative tracked 0 mM to 1.7 mM glucose chamber.** We set up a chamber with 0 mM glucose in the left hydrogel block and 1.7 mM glucose in the right hydrogel block and imaged for approximately 12 h. We began tracking hyphae using our image processing code 80 min after the start of imaging. Color of the track indicates the time the growth occurred. Color bar is in Fig 1D. Scale bar is 100 µm. (Available: <u>10.5281/zenodo.25641027</u>)

**Movie S3. Hyphal tracks of all hyphae growing in the 0 mM to 1.7 mM glucose chamber starting from a single origin.** Tracks of all hyphal growth in all replicates of the 0 mM to 1.7 mM glucose chamber started from a single origin in the center of the movie. The hydrogel block with 1.7 mM glucose is on the right side of the chamber. Color of the track indicates the time the growth occurred. Color bar is in Fig 1D. Scale bar is 100 µm. (Available: <u>10.5281/zenodo.25641027</u>)

**Movie S4. Hyphal tracks of all hyphae growing in the 1.7 mM to 1.7 mM glucose chamber starting from a single origin.** Tracks of all hyphal growth in all replicates of the 1.7 mM to 1.7 mM glucose chamber started from a single origin in the center of the movie. Color of the track indicates the time the growth occurred. Color bar is in Fig 1D. Scale bar is 100 µm. (Available: <u>10.5281/zenodo.25641027</u>)

**Movie S5. Hyphal tracks of all hyphae growing in the 1.7 mM glucose to 1.7 mM glucose +0.8 mM 2-deoxyglucose chamber starting from a single origin.** Tracks of all hyphal growth in all replicates of the 1.7 mM glucose to 1.7 mM glucose + 0.8 mM 2-deoxyglucose chamber started from a single origin in the center of the movie. The hydrogel block with 1.7 mM glucose + 0.8 mM 2-deoxyglucose is on the right side of the chamber. Color of the track indicates the time the growth occurred. Color bar is in Fig 1D. Scale bar is 100 µm. (Available: <u>10.5281/zenodo.25641027</u>)

**Movie S6. Hyphal tracks of all hyphae growing in the 1.7 mM to 2.5 mM glucose chamber starting from a single origin.** Tracks of all hyphal growth in all replicates of the 1.7 mM to 2.5 mM glucose chamber started from a single origin in the center of the movie. The hydrogel block with 2.5 mM glucose is on the right side of the chamber. Color of the track indicates the time the growth occurred. Color bar is in Fig 1D. Scale bar is 100 µm. (Available: <u>10.5281/zenodo.25641027</u>)

**Movie S7. Hyphal tracks of all hyphae that reach at least 500 µm in length growing in the 1.7 mM to 1.7 mM glucose chamber starting from a single origin.** Tracks of hyphal growth in all replicates of the 1.7 mM to 1.7 mM glucose chamber of all hyphae that reach at least 500 µm in length started from a single origin in the center of the movie. Color of the track indicates the time the growth occurred. Color bar is in Fig 1D. Scale bar is 100 µm. (Available: <u>10.5281/zenodo.25641027</u>)

**Movie S8. Hyphal tracks of all hyphae that reach at least 500 µm in length growing in the 0 mM to 1.7 mM glucose chamber starting from a single origin.** Tracks of hyphal growth in all replicates of the 0 mM to 1.7 mM glucose chamber of all hyphae that reach at least 500 µm in length started from a single origin in the center of the movie. The hydrogel block with 1.7 mM glucose is on the right side of the chamber. Color of the track indicates the time the growth occurred. Color bar is in Fig 1D. Scale bar is 100 µm. (Available: <u>10.5281/zenodo.25641027</u>)

**Movie S9. Hyphal tracks of all hyphae that reach at least 500 µm in length growing in the 1.7 mM glucose to 1.7 mM glucose + 0.8 mM 2-deoxyglucose chamber starting from a single origin.** Tracks of hyphal growth in all replicates of the 1.7 mM glucose to 1.7 mM glucose + 0.8 mM 2-deoxyglucose chamber of all hyphae that reach at least 500 µm in length started from a single origin in the center of the movie. The hydrogel block with 1.7 mM glucose + 0.8 mM 2-deoxyglucose is on the right side of the chamber. Color of the track indicates the time the growth occurred. Color bar is in Fig 1D. Scale bar is 100 µm. (Available: <u>10.5281/zenodo.25641027</u>)

**Movie S10. Hyphal tracks of all hyphae that reach at least 500 µm in length growing in the 1.7 mM to 2.5 mM glucose chamber starting from a single origin.** Tracks of hyphal growth in all replicates of the 1.7 mM to 2.5 mM glucose chamber of all hyphae that reach at least 500 µm in length started from a single origin in the center of the movie. The hydrogel block with 2.5 mM glucose is on the right side of the chamber. Color of the track indicates the time the growth occurred. Color bar is in Fig 1D. Scale bar is 100 µm. (Available: <u>10.5281/zenodo.25641027</u>)

## SI Datasets

**Dataset S1. Underlying data to generate all summary figures.**

**Dataset S2. Tracking data for all hyphal tips. (Available: <u>10.5281/zenodo.25641027</u>)**

**Dataset S3. Tracking data for hyphae. (Available: <u>10.5281/zenodo.25641027</u>)**

## REFERENCES

1. Denning DW. Global incidence and mortality of severe fungal disease. Lancet Infect Dis. 2024;24(7):e428–e38. Epub 20240112. doi: 10.1016/s1473-3099(23)00692-8. PubMed PMID: 38224705.

2. Savary S, Ficke A, Aubertot J-N, Hollier C. Crop losses due to diseases and their implications for global food production losses and food security. Food Security. 2012;4:519–437. doi: 10.1007/s12571-012-0200-5.

3. Fisher MC, Henk DA, Briggs CJ, Brownstein JS, Madoff LC, McCraw SL, et al. Emerging fungal threats to animal, plant and ecosystem health. Nature. 2012;484(7393):186–94. Epub 2012/04/14. doi: 10.1038/nature10947. PubMed PMID: 22498624; PubMed Central PMCID: PMCPMC3821985.

4. Roper M, Ellison C, Taylor JW, Glass NL. Nuclear and genome dynamics in multinucleate ascomycete fungi. Curr Biol. 2011;21(18):R786–93. doi: 10.1016/j.cub.2011.06.042. PubMed PMID: 21959169; PubMed Central PMCID: PMCPMC3184236.

5. Clark-Cotton MR, Jacobs KC, Lew DJ. Chemotropism and Cell-Cell Fusion in Fungi. Microbiol Mol Biol Rev. 2022;86(1):e0016521. Epub 20220209. doi: 10.1128/mmbr.00165-21. PubMed PMID: 35138122; PubMed Central PMCID: PMCPMC8826960.

6. Turrà D, Nordzieke D, Vitale S, El Ghalid M, Di Pietro A. Hyphal chemotropism in fungal pathogenicity. Semin Cell Dev Biol. 2016;57:69–75. Epub 20160502. doi: 10.1016/j.semcdb.2016.04.020. PubMed PMID: 27150623.

7. Turrà D, El Ghalid M, Rossi F, Di Pietro A. Fungal pathogen uses sex pheromone receptor for chemotropic sensing of host plant signals. Nature. 2015;527(7579):521–4. Epub 20151026. doi: 10.1038/nature15516. PubMed PMID: 26503056.

8. Vangalis V, Markakis EA, Knop M, Pietro AD, Typas MA, Papaioannou IA. Components of TOR and MAP kinase signaling control chemotropism and pathogenicity in the fungal pathogen Verticillium dahliae. Microbiol Res. 2023;271:127361. Epub 20230312. doi: 10.1016/j.micres.2023.127361. PubMed PMID: 36921400.

9. Yamamoto R, Miki H, Itani A, Takeshita N. Hyphae of the fungus Aspergillus nidulans demonstrate chemotropism to nutrients and pH. PLoS Biol. 2024;22(7):e3002726. Epub 20240730. doi: 10.1371/journal.pbio.3002726. PubMed PMID: 39078817; PubMed Central PMCID: PMCPMC11288418.

10. Reyes-Chavez B, Kerkaert JD, Huberman LB. The carbohydrate utilization regulator Cbr1 coordinates nutrient-specific gene activation with selective carbon catabolite repression in a basidiomycete yeast. PLoS Biol. 2026;24(9):e3003983. Epub 20260901. doi: 10.1371/journal.pbio.3003983. PubMed PMID: 42679006; PubMed Central PMCID: PMCPMC13561427.

11. Pelicano H, Martin DS, Xu RH, Huang P. Glycolysis inhibition for anticancer treatment. Oncogene. 2006;25(34):4633–46. doi: 10.1038/sj.onc.1209597. PubMed PMID: 16892078.

12. Znameroski EA, Li X, Tsai JC, Galazka JM, Glass NL, Cate JH. Evidence for transceptor function of cellodextrin transporters in Neurospora crassa. J Biol Chem. 2014;289(5):2610–9. Epub 20131216. doi: 10.1074/jbc.M113.533273. PubMed PMID: 24344125; PubMed Central PMCID: PMCPMC3908395.

13. Ozcan S, Dover J, Johnston M. Glucose sensing and signaling by two glucose receptors in the yeast Saccharomyces cerevisiae. EMBO J. 1998;17(9):2566–73. Epub 1998/06/20. doi: 10.1093/emboj/17.9.2566. PubMed PMID: 9564039; PubMed Central PMCID: PMC1170598.

14. Ozcan S, Dover J, Rosenwald AG, Wölfl S, Johnston M. Two glucose transporters in Saccharomyces cerevisiae are glucose sensors that generate a signal for induction of gene expression. Proc Natl Acad Sci U S A. 1996;93(22):12428–32. doi: 10.1073/pnas.93.22.12428. PubMed PMID: 8901598; PubMed Central PMCID: PMCPMC38008.

15. Bisson LF, Neigeborn L, Carlson M, Fraenkel DG. The SNF3 gene is required for high-affinity glucose transport in Saccharomyces cerevisiae. J Bacteriol. 1987;169(4):1656–62. doi: 10.1128/jb.169.4.1656-1662.1987. PubMed PMID: 3549699; PubMed Central PMCID: PMCPMC211996.

16. Ng TS, Chew SY, Rangasamy P, Mohd Desa MN, Sandai D, Chong PP, et al. SNF3 as High Affinity Glucose Sensor and Its Function in Supporting the Viability of Candida glabrata under Glucose-Limited Environment. Front Microbiol. 2015;6:1334. Epub 20151201. doi: 10.3389/fmicb.2015.01334. PubMed PMID: 26648919; PubMed Central PMCID: PMCPMC4664639.

17. Riquelme M, Reynaga-Peña CG, Gierz G, Bartnicki-García S. What determines growth direction in fungal hyphae? Fungal Genet Biol. 1998;24(1-2):101–9. doi: 10.1006/fgbi.1998.1074. PubMed PMID: 9742196.

18. Araujo-Palomares CL, Riquelme M, Castro-Longoria E. The polarisome component SPA-2 localizes at the apex of Neurospora crassa and partially colocalizes with the Spitzenkörper. Fungal Genet Biol. 2009;46(8):551–63. Epub 20090310. doi: 10.1016/j.fgb.2009.02.009. PubMed PMID: 19281855.

19. Zheng P, Nguyen TA, Wong JY, Lee M, Nguyen TA, Fan JS, et al. Spitzenkörper assembly mechanisms reveal conserved features of fungal and metazoan polarity scaffolds. Nat Commun. 2020;11(1):2830. Epub 20200605. doi: 10.1038/s41467-020-16712-9. PubMed PMID: 32503980; PubMed Central PMCID: PMCPMC7275032.

20. Riquelme M, Sánchez-León E. The Spitzenkörper: a choreographer of fungal growth and morphogenesis. Curr Opin Microbiol. 2014;20:27–33. Epub 20140522. doi: 10.1016/j.mib.2014.04.003. PubMed PMID: 24858006.

21. Riquelme M, Bredeweg EL, Callejas-Negrete O, Roberson RW, Ludwig S, Beltrán-Aguilar A, et al. The Neurospora crassa exocyst complex tethers Spitzenkörper vesicles to the apical plasma membrane during polarized growth. Mol Biol Cell. 2014;25(8):1312–26. Epub 20140212. doi: 10.1091/mbc.E13-06-0299. PubMed PMID: 24523289; PubMed Central PMCID: PMCPMC3982996.

22. Riquelme M, Bartnicki-Garcia S. Key differences between lateral and apical branching in hyphae of Neurospora crassa. Fungal Genet Biol. 2004;41(9):842–51. doi: 10.1016/j.fgb.2004.04.006. PubMed PMID: 15288020.

23. Held M, Kašpar O, Edwards C, Nicolau DV. Intracellular mechanisms of fungal space searching in microenvironments. Proc Natl Acad Sci U S A. 2019;116(27):13543–52. Epub 20190618. doi: 10.1073/pnas.1816423116. PubMed PMID: 31213536; PubMed Central PMCID: PMCPMC6613077.

24. Watters MK, Humphries C, De Vries I, Griffiths AJ. A homeostatic set point for branching in Neurospora crassa. Mycological Research. 2000;104(5):557–63.

25. O’Donnell AF, McCartney RR, Chandrashekarappa DG, Zhang BB, Thorner J, Schmidt MC. 2-Deoxyglucose impairs Saccharomyces cerevisiae growth by stimulating Snf1-regulated and α-arrestin-mediated trafficking of hexose transporters 1 and 3. Mol Cell Biol. 2015;35(6):939–55. Epub 20141229. doi: 10.1128/mcb.01183-14. PubMed PMID: 25547292; PubMed Central PMCID: PMCPMC4333089.

26. Lorenz MC, Pan X, Harashima T, Cardenas ME, Xue Y, Hirsch JP, et al. The G protein-coupled receptor gpr1 is a nutrient sensor that regulates pseudohyphal differentiation in Saccharomyces cerevisiae. Genetics. 2000;154(2):609–22. doi: 10.1093/genetics/154.2.609. PubMed PMID: 10655215; PubMed Central PMCID: PMCPMC1460933.

27. Kraakman L, Lemaire K, Ma P, Teunissen AW, Donaton MC, Van Dijck P, et al. A Saccharomyces cerevisiae G-protein coupled receptor, Gpr1, is specifically required for glucose activation of the cAMP pathway during the transition to growth on glucose. Mol Microbiol. 1999;32(5):1002–12. Epub 1999/06/11. PubMed PMID: 10361302.

28. Lemaire K, Van de Velde S, Van Dijck P, Thevelein JM. Glucose and sucrose act as agonist and mannose as antagonist ligands of the G protein-coupled receptor Gpr1 in the yeast Saccharomyces cerevisiae. Mol Cell. 2004;16(2):293-9. doi: 10.1016/j.molcel.2004.10.004. PubMed PMID: 15494315.

29. Li L, Borkovich KA. GPR-4 is a predicted G-protein-coupled receptor required for carbon source-dependent asexual growth and development in Neurospora crassa. Eukaryot Cell. 2006;5(8):1287–300. Epub 2006/08/10. doi: 10.1128/ec.00109-06. PubMed PMID: 16896213; PubMed Central PMCID: PMC1539153.

30. Dos Reis TF, Mellado L, Lohmar JM, Silva LP, Zhou JJ, Calvo AM, et al. GPCR-mediated glucose sensing system regulates light-dependent fungal development and mycotoxin production. PLoS Genet. 2019;15(10):e1008419. Epub 20191014. doi: 10.1371/journal.pgen.1008419. PubMed PMID: 31609971; PubMed Central PMCID: PMCPMC6812930.

31. Gao J, Liu H, Jin Y, Luo Y, Huang K, Liang Z. Glucose and HODEs regulate Aspergillus ochraceus quorum sensing through the GprC-AcyA pathway. Cell Mol Life Sci. 2024;81(1):241. Epub 20240529. doi: 10.1007/s00018-024-05160-z. PubMed PMID: 38806811; PubMed Central PMCID: PMCPMC11133280.

32. Li J, Liu Q, Li J, Lin L, Li X, Zhang Y, et al. RCO-3 and COL-26 form an external-to-internal module that regulates the dual-affinity glucose transport system in *Neurospora crassa*. Biotechnol Biofuels. 2021;14(1):33. Epub 2021/01/30. doi: 10.1186/s13068-021-01877-2. PubMed PMID: 33509260; PubMed Central PMCID: PMCPMC7841889.

33. Madi L, McBride SA, Bailey LA, Ebbole DJ. rco-3, a gene involved in glucose transport and conidiation in Neurospora crassa. Genetics. 1997;146(2):499–508. Epub 1997/06/01. PubMed PMID: 9178001; PubMed Central PMCID: PMC1207992.

34. Berg HC, Brown DA. Chemotaxis in Escherichia coli analysed by three-dimensional tracking. Nature. 1972;239(5374):500–4. doi: 10.1038/239500a0. PubMed PMID: 4563019.

35. Waite AJ, Frankel NW, Emonet T. Behavioral Variability and Phenotypic Diversity in Bacterial Chemotaxis. Annu Rev Biophys. 2018;47:595–616. Epub 20180404. doi:10.1146/annurev-biophys-062215-010954. PubMed PMID: 29618219; PubMed Central PMCID: PMCPMC5989721.

36. McCluskey K, Wiest A, Plamann M. The Fungal Genetics Stock Center: a repository for 50 years of fungal genetics research. J Biosci. 2010;35(1):119–26. Epub 2010/04/24. PubMed PMID: 20413916.

37. Vogel H. A convenient growth medium for *Neurospora* (medium N). Microbial Genetics Bulletin. 1956;13(4):42–3.

